# *APOE4* drives neutrophil immunometabolic dysfunction and bacterial infection susceptibility by impairing copper-glutathione homeostasis

**DOI:** 10.64898/2026.12.07.771217

**Authors:** Alon Millet, Emilia S. Areerasd, Neil M. Neumann, Bertrand J. Wong, Vera Alexeeva, Ethan S. Seltzer, Joao A. Paulo, Steven P. Gygi, Sjoukje van der Stegen, Sohail F. Tavazoie

## Abstract

Common variants of *APOE* are major risk factors for diverse diseases, including Alzheimer’s disease and cancer progression, but the pathophysiological basis for these associations remains elusive. We report that the *APOE4* variant reduces the abundance and function of neutrophils, essential mediators of innate pathogen defense. Neutrophils from *APOE4* carriers harbor ∼80% more intracellular copper, an inhibitor of the glutathione-regulating enzyme Gsr. This impairs cellular redox homeostasis, limiting neutrophil activity and increasing the susceptibility of *APOE4* mice to bacterial infection. Consistently, analysis of UK Biobank and a cohort of healthy donors jointly reveal that *APOE4* carriers have fewer and less functional neutrophils. Importantly, we demonstrate that pharmacologic copper chelation rescues neutrophil function in *APOE4* mice and human iPSC-derived neutrophils, demonstrating that these defects are pharmacologically reversible. Our findings uncover a critical role for *APOE4* in regulating the metabolism, function, and survival of neutrophils, implicating neutrophilic immunometabolic dysfunction in *APOE4*-driven disorders.

## INTRODUCTION

Apolipoprotein E (APOE) is a secreted protein named for its function as a component of lipoprotein particles. *APOE* is highly polymorphic in the human population, with three common variants (*APOE2*, *APOE3*, and *APOE4*) all occurring with allele frequencies greater than 10% globally^1^. These alleles vary by only one or two amino acid residues but are strongly linked to a wide range of human diseases, including differential risk for Alzheimer’s disease (AD)^2,3^, melanoma progression and metastasis^4^, COVID mortality^5^, atherosclerosis^6^, hyperlipidemia^7,8^, and other conditions. Despite considerable research, a conceptual framework for the mechanisms by which *APOE* variants act to modulate risk for so many diverse states is lacking. While *APOE* variants are known to act as broad immunomodulators, with *APOE4* driving hyperinflammation and *APOE2* repressing inflammation relative to the *APOE3* allele, the specific processes by which *APOE* variants regulate immune system responsiveness and activation are largely unknown^9,10^.

Proposed models seeking to clarify these questions have typically focused on differential lipid metabolism and kinetics^11,12^, altered binding affinity to one or more of *APOE*’s various receptors^13,14^, and impairments in protein translation efficiency^15^, highlighting the pleiotropy of *APOE*’s effects. However, past work has almost exclusively examined the roles of *APOE* variants in disparate disease contexts such as AD, cancer metastasis, atherosclerosis, and infection^16–18^, nominating biological pathways with specific disease relevance but failing to elucidate the fundamental and conserved functions of *APOE*. Given the breadth of human germline genetic variants that enforce alterations in baseline immunity^19,20^, we wondered whether *APOE* might exert upstream effects on the physiological or non-diseased immune system. We thus sought to probe the *APOE*-variant immunological landscape prior to disease onset to clarify how *APOE* alleles might prime the immune system for differential responses to subsequent immunological insults.

## RESULTS

### *APOE4* mice exhibit reduced neutrophil abundance and function

As the bone marrow gives rise to most immune cell types that populate the blood^21^, profiling of the marrow can provide a comprehensive snapshot of the state of the immune system at the organismal level. We thus used flow cytometry to measure the abundance of major immune cell types in the bone marrow of mice bearing distinct homozygous human *APOE* alleles (*APOE2*, *APOE3*, or *APOE4*) knocked into the murine *Apoe* locus (henceforth referred to as *E2*, *E3*, and *E4* mice). Our measurement revealed a striking and robust reduction in neutrophil frequency in the bone marrow of *E4* mice (**Fig 1A, Fig S1A**). To validate these results, we leveraged the large-scale human data provided by UKBioBank to analyze complete blood count data from patients with available *APOE* genotype calls. As with our murine models, we observed a significant reduction in neutrophil abundance in the blood of *APOE4* carriers in this ∼60k donor cohort (**Fig 1B**). Of note, UKBioBank provides calls for homozygosity or heterozygosity, enabling us to determine whether the effect of *APOE4* is dose dependent. Consistent with dose dependence, individuals with two copies of *APOE4* exhibited a greater reduction in circulating neutrophil levels than those with a single copy (**Fig 1B**). As a control, we also considered lymphocyte abundance and found no evidence of association between lymphocyte count and *APOE* allele (**Fig S1B**). These findings span two model systems and reveal that *APOE4*-bearing humans and mice exhibit reduced abundance of neutrophils.

**Figure 1.**
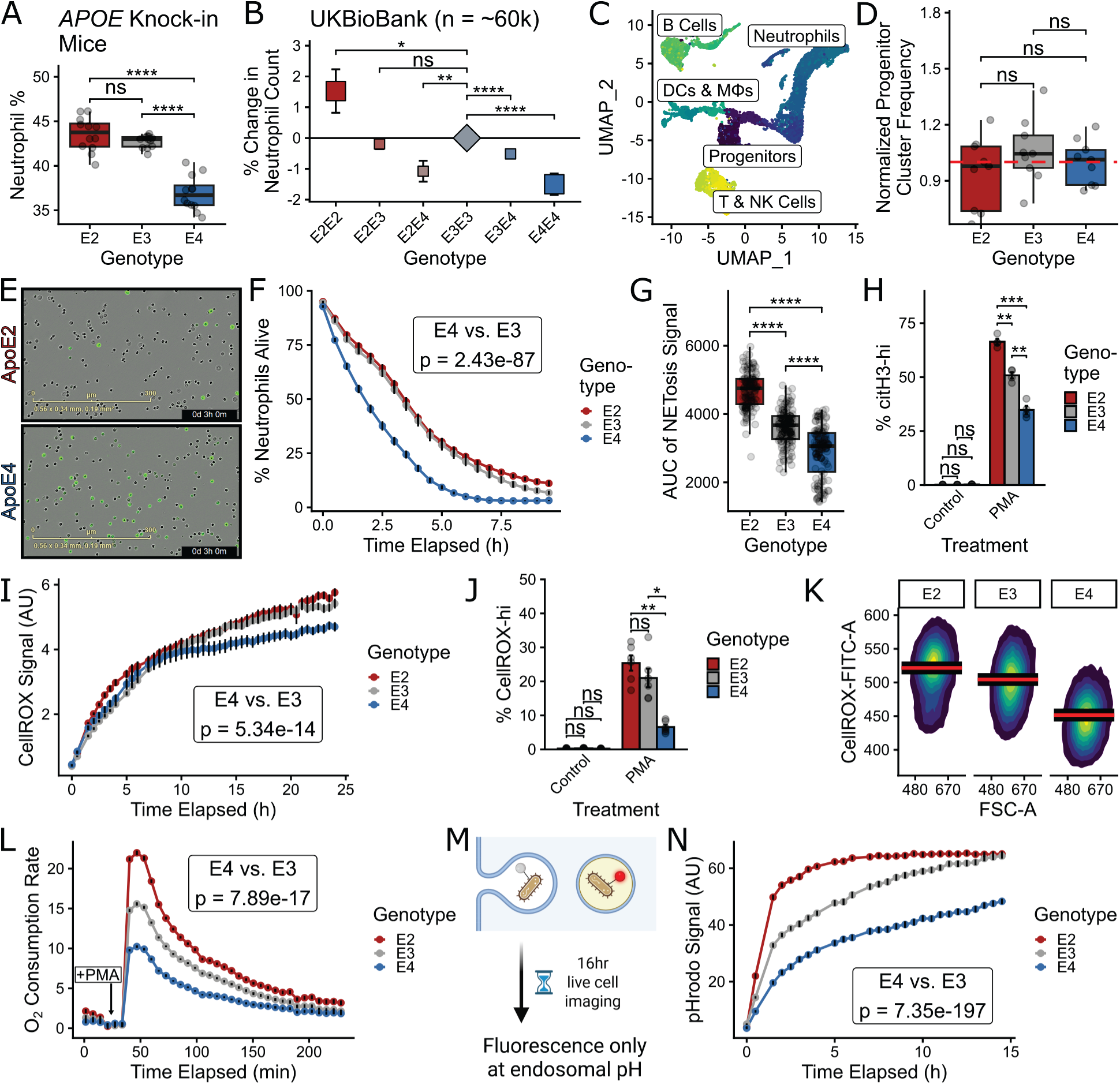
**A.** Neutrophil frequency in *E2*, *E3*, and *E4* mouse bone marrow. **B.** Relative neutrophil abundance in human blood across UKBioBank (n = ∼60k), grouped by *APOE* genotype. **C.** UMAP of all cells profiled from the bone marrow and spleen of *E2*, *E3*, and *E4* mice by single-cell RNA-seq. **D.** Normalized abundance of neutrophil progenitor clusters in *E2*, *E3*, and *E4* mice from single-cell RNA-seq data. **E.** Representative images of *E2* and *E4* neutrophils isolated from murine bone marrow from a live-cell imaging system tracking viability with a DNA dye. **F.** Time course of *E2*, *E3*, and *E4* neutrophil viability *ex vivo*. **G.** Area under the curve of NETosis signal, quantified by production of characteristic diffuse DNA objects over 24h after treatment with PMA. **H.** Percentage of neutrophils positive for citH3 with or without PMA induction as quantified by intracellular flow cytometry. **I.** Time course of *E2*, *E3*, and *E4* neutrophil ROS signal as quantified by CellROX, a ROS-reactive dye, on a live-cell imaging system. **J.** Percentage of neutrophils staining in the top fraction of CellROX positivity as measured by flow cytometry. **K.** Representative flow cytometry profiles for *E2*, *E3*, and *E4* neutrophils after treatment with PMA. **L.** Oxygen consumption rate in *E2*, *E3*, and *E4* neutrophils before and after PMA injection as measured by a Seahorse system. **M.** Schematic of the phagocytosis assay, using *E. coli* particles conjugated to the pH-sensitive fluorophore pHrodo Red. **N.** Time course of *E2*, *E3*, and *E4* neutrophil phagocytosis signal in a live-cell imaging system.

Despite representing nearly half of all cells in murine bone marrow, neutrophils are very short-lived and must be repopulated by the bone marrow stem cell niche with rapid kinetics for their levels to be maintained^22,23^. To determine whether dysregulated progenitor differentiation could be the cause of this reduction, we performed single-cell RNA sequencing (RNA-seq) of the bone marrow and spleens of *E2*, *E3*, and *E4* mice (**Fig 1C**). We observed no alterations in progenitor population frequencies across these *APOE* variant mouse models (**Fig 1D**). To address whether increased neutrophil egress from the bone marrow niche was responsible, we ran a complete blood count (CBC) on blood of *E3* and *E4* mice. While we observed a modest increase in neutrophil abundance in *E4* blood, the magnitude of this effect was insufficient to account for the much larger reduction in bone marrow neutrophil frequency (**Fig S1C**)–particularly given that murine blood, unlike that of humans, harbors a negligible fraction of the total organismal neutrophil pool^24^. Finally, to determine whether impaired survival may be the cause of reduced *E4* neutrophil abundance, we isolated mature neutrophils from the bone marrow of *E2*, *E3*, and *E4* mice and tracked their viability *ex vivo* using live-cell imaging. Strikingly, we observed that *E4* neutrophils displayed substantially reduced survival *ex vivo*, with a half-life nearly 50% shorter than that of their *E2* and *E3* counterparts (**Fig 1E-F**). These findings reveal that the *APOE4* genotype likely impairs neutrophil survival, reducing organismal neutrophil abundance as quantified from bone marrow.

Given the severity of the observed neutrophil survival defect, we questioned whether *E4* neutrophils might also be impaired in their essential immunologic functions. Neutrophils mediate immunity chiefly through two key processes: NETosis, a form of controlled cell death in which neutrophilic chromatin is expelled to entrap pathogens, and oxidative burst, the accumulation of reactive oxygen species (ROS) that can be deployed against pathogens for cell killing^25,26^. We first assessed whether *E4* neutrophils exhibited altered NETosis capacity by live-cell imaging of NETotic DNA clumps. Upon induction with phorbol myristate acetate (PMA), a commonly used activator of neutrophil activity via the PKC pathway, neutrophils isolated from the bone marrow of *E4* mice showed reduced NETosis relative to neutrophils isolated from *E2* and *E3* mice (**Fig 1G**). We additionally assayed NETosis using intracellular flow cytometry for citrullinated histone H3 (citH3), a unique chromatin modification that is deposited by neutrophils during NETosis^27^. We observed reduced citH3 positivity in *E4* neutrophils relative to their *E2* and *E3* counterparts after induction with PMA (**Fig 1H**). Importantly, this was not confounded by premature activation, as neutrophils not induced with PMA were uniformly citH3-negative. These findings reveal that *E4* neutrophils exhibit reduced NETosis.

We next assessed oxidative burst capacity by measuring ROS using the fluorometric intracellular stain CellROX. In a live-cell imaging system, *E4* neutrophils exhibited markedly reduced ability to accumulate ROS upon induction with PMA (**Fig 1I**). This was also true when quantified by flow cytometry, with fewer *E4* neutrophils staining as CellROX-hi after PMA induction relative to *E2* or *E3* neutrophils (**Fig 1J-K**). As an orthogonal approach, we evaluated oxidative burst by measuring cellular oxygen consumption in real time using the Seahorse system. Upon addition of PMA, neutrophils from all genetic backgrounds displayed immediate and sharp increases in oxygen consumption; however, this peak was dampened in *E4* neutrophils relative to *E2* or *E3* neutrophils, consistent with a reduced magnitude of oxidative burst (**Fig 1L**). Of note, this was paired with an increase in extracellular acidification rate in *E4* neutrophils (**Fig S1D**), potentially indicating that these cells rely more heavily on glycolysis to sustain cellular metabolism during oxidative burst. Taken together, these data demonstrate that *E4* neutrophils also exhibit reduced oxidative burst capacity.

Finally, although NETosis and oxidative burst are the primary effector functions of neutrophils, phagocytosis is also an essential immunologic response carried out by these cells^28^. We therefore assessed phagocytic capacity by co-culturing neutrophils with pHrodo Red-labeled *E. coli* bioparticles (**Fig 1M**). Live-cell imaging demonstrated that, consistent with other functions, *E4* neutrophils exhibited strongly delayed kinetics as well as reduced magnitude of phagocytosis relative to *E2* and *E3* neutrophils (**Fig 1N**). Overall, these data reveal that *E4* neutrophils are profoundly impaired with respect to survival as well as NETosis, oxidative burst, and phagocytosis.

### *APOE4* neutrophils display impaired cellular redox homeostasis

We next sought to define the mechanism underlying the survival and functional defects of *E4* neutrophils. To this end, we performed bulk RNA-seq on flow-sorted neutrophils isolated from the bone marrow of *E2*, *E3*, and *E4* mice (**Fig 2A**). Pathway analysis revealed that *E4* neutrophils expressed lower levels of genes associated with cellular redox balance, most exemplified by several genes involved in glutathione homeostasis (**Fig 2B**). To confirm this finding, we reanalyzed single-cell data of murine immune cells in both melanoma^4^ and COVID infection^5^, two disease contexts in which *APOE* variants correlate with patient outcomes. In both cases, we observed a strong reduction in expression of glutathione-related genes in *E4* neutrophils (**Fig S2A-B**). Cellular glutathione exists in either its reduced (GSH) or oxidized state (GSSG); the reduced form is consumed by diverse glutathione peroxidases to neutralize ROS, while it is generated either by *de novo* synthesis via glutamate-cysteine ligase (Gcl) or by reduction of GSSG back to GSH via glutathione disulfide reductase (Gsr) (**Fig 2C**). Of note, abundant glutathione stores are essential for all cells^29–31^ but particularly critical for neutrophils, which rely on glutathione to buffer against ROS and to license cell activation and oxidative burst in response to pathogens^32^.

**Figure 2.**
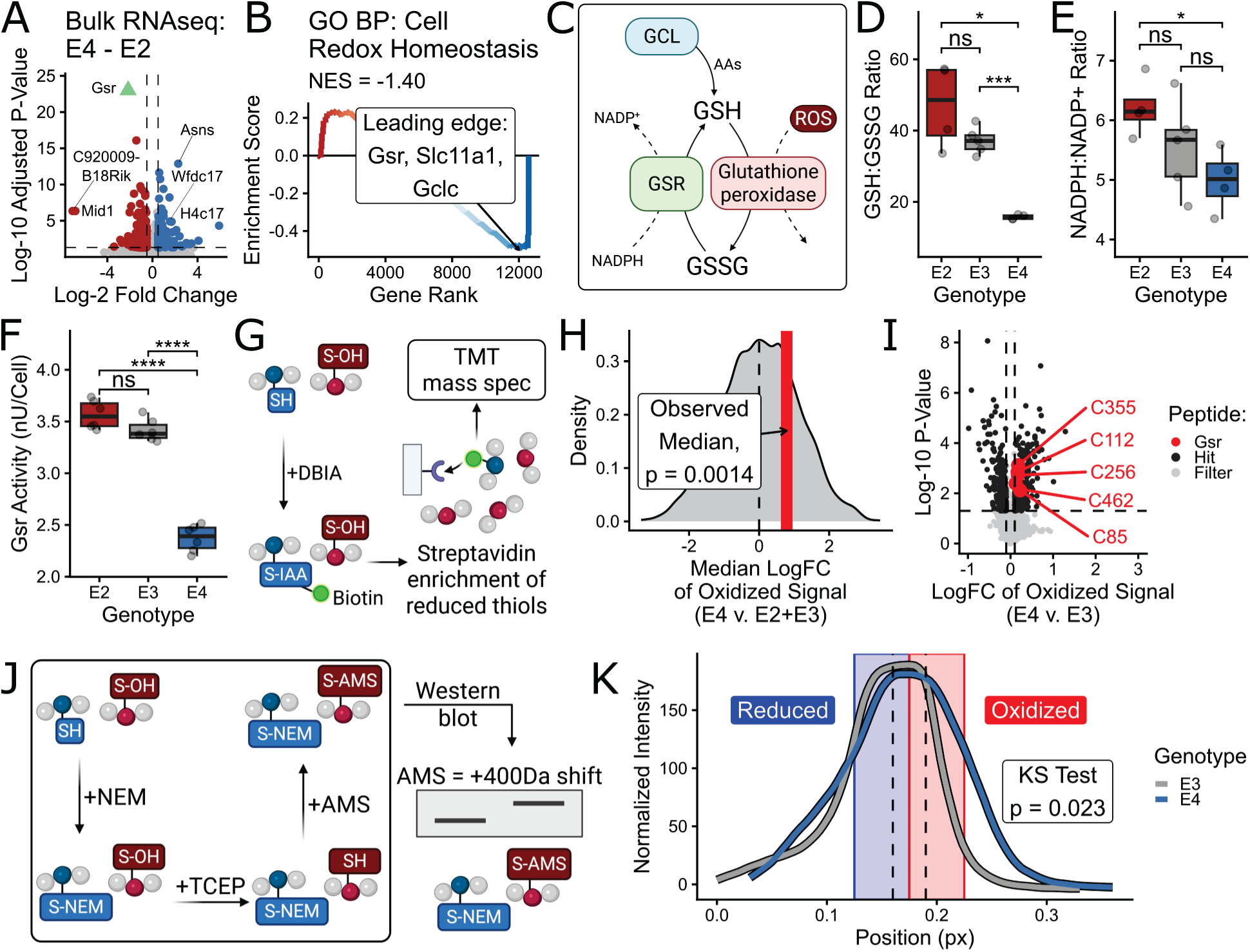
**A.** Volcano plot from bulk RNA-seq of *E2* and *E4* neutrophils. Positive fold change reflects increased expression in *E4*. **B.** Gene set enrichment analysis score of the “cell redox homeostasis” GO term, showing depletion in *E4* neutrophils. **C.** Schematic of the GSH:GSSG metabolic cycle. **D-E.** GSH:GSSG and NADPH:NADP+ ratios in *E2*, *E3*, and *E4* neutrophils as quantified by redox-sensitive mass spectrometry. **F.** Gsr activity quantified in *E2*, *E3*, and *E4* neutrophil lysates in a colorimetric assay. **G.** Schematic of the cysteine proteomics profiling approach to specifically enrich for reduced thiol groups. **H.** Median log-2 fold change in oxidized signal from DBIA proteomics. The null distribution in grey is generated from 10,000 permutations shuffling sample identities while the red line shows the real observed value. **I.** Volcano plot of the relative oxidation signal of peptides between *E3* and *E4* neutrophils. All reactive cysteines detected in Gsr are marked in red. **J.** Schematic of the AMS western blot approach to distinguish between reduced and oxidized proteins. **K.** Densitometric profiles of Gsr in *E3* and *E4* neutrophils.

To determine whether this transcriptional deficit in glutathione pathways manifests in a metabolic phenotype, we used redox-sensitive mass spectrometry to quantify the levels of oxidized and reduced metabolites in neutrophils isolated from *E2*, *E3*, and *E4* mice. In healthy cells, the ratio of reduced to oxidized glutathione (GSH:GSSG) is generally ∼40:1^33,34^. We found that while both *E2* and *E3* neutrophils had GSH:GSSG ratios in this range, *E4* neutrophils had a GSH:GSSG ratio of approximately 16:1, indicative of a substantially more oxidized glutathione pool (**Fig 2D**). This was paired with a ∼20% reduction in NADPH:NADP^+^ ratio in *E4* neutrophils compared to *E2* and *E3* neutrophils (**Fig 2E**), congruent with higher cellular redox stress^35^. These findings demonstrate that the glutathione and NADPH stores of *E4* neutrophils are significantly more oxidized.

We next aimed to determine how impaired redox homeostasis arises in *E4* neutrophils. Based on our RNA-seq data, we identified alterations in Gsr as a likely cause, particularly given prior work establishing a key role for Gsr in murine neutrophil function^36,37^. As Gsr is essential for maintaining the GSH pool, we hypothesized that impaired redox balance in *E4* neutrophils was driven by reduced Gsr function. To evaluate this, we directly quantified Gsr function in cell lysates generated from neutrophils isolated from *E2*, *E3*, and *E4* mice. Consistent with our hypothesis, *E4* neutrophil lysates displayed a ∼33% reduction in Gsr activity (**Fig 2F**). The scale of this defect in a critical metabolic pathway suggested that *E4* neutrophils might leverage compensatory mechanisms to attempt to ameliorate this oxidative stress. We considered two such mechanisms: upregulation of *de novo* glutathione synthesis and increased reliance on alternative ROS scavengers such hypotaurine and betaine. We assessed these possibilities using mass-spectrometry based metabolomics and lipidomics, finding that *E4* neutrophils had both an elevated total GSH pool size and marked increases in hypotaurine and betaine relative to their *E2* and *E3* counterparts (**Fig S2C-G**). Importantly, while these compensatory mechanisms may support cellular health in the context of significant glutathione dyshomeostasis, our data demonstrate that such measures are insufficient to completely rescue *E4* neutrophil survival or function. Collectively, these data show that *E4* neutrophils exhibit reduced Gsr activity, consistent with the observed depletion of the GSH:GSSG ratio in these cells.

Given this redox impairment, we expected *E4* neutrophils to contain elevated ROS levels even in the absence of PMA induction. While we observed a moderate, non-significant increase in resting CellROX signal in *E4* neutrophils relative to their *E3* counterparts (**Fig S2H**), the ratio of resting CellROX signal in neutrophils relative to the total bone marrow population was significantly elevated in *E4* mice (**Fig S2I-J**). This suggested a neutrophil-specific impairment that might be masked by protein thiol buffering whereby free ROS may be rapidly neutralized in resting cells. To evaluate the degree of neutrophil protein oxidation in an unbiased manner, we isolated cellular proteins and reacted them with desthiobiotin-iodoacetamide (DBIA), a chemical probe for reduced thiols that can be enriched by streptavidin pulldown prior to analysis by tandem mass tag proteomics (**Fig 2G**). We performed this method on protein lysates from *E2*, *E3*, and *E4* neutrophils to identify peptides that are more oxidized or reduced in *E4* neutrophils proteome-wide. Globally, we observed that proteins from *E4* neutrophils had a significant increase in median oxidation signal relative to *E2* or *E3* neutrophils, confirming that the *E4* neutrophil protein landscape is more oxidized (**Fig 2H**). One such protein with increased oxidation was Gsr itself. As Gsr is a thiol-rich protein, we identified five Gsr cysteines with detectable thiol reactivity, all of which were significantly more oxidized in *E4* relative to *E3* (**Fig 2I**).

To confirm these findings, we utilized AMS western blotting, a technique in which the differential reactivity of reduced and oxidized thiols is exploited to permit conjugation of ligands with distinct masses, allowing oxidized and reduced proteins to be discriminated by gel electrophoresis (**Fig 2J**). We used this approach on protein lysates from *E3* and *E4* neutrophils to determine whether Gsr itself was indeed more oxidized in *E4* neutrophils. In keeping with our DBIA proteomics data, we found that there was a significant shift toward more oxidized forms of Gsr, consistent with a more oxidized intracellular environment (**Fig 2K, Fig S2K-L**). Collectively, these data establish *E4* neutrophils as broadly impaired in cellular redox balance, glutathione homeostasis, and activity of Gsr, the key enzyme for regenerating reduced glutathione, with widespread protein oxidation resulting as a downstream consequence.

### Redox dyshomeostasis is the driver of *APOE4* neutrophil defects

The above findings revealed that *E4* neutrophils exhibit impaired glutathione homeostasis, but whether this defect contributes to the observed functional deficits remained unknown. We therefore utilized several pharmacological modulators of glutathione balance to establish whether redox dyshomeostasis was causally linked to these functional defects (**Fig 3A**). First, we aimed to rescue the *E4* neutrophil survival deficit by directly supplying reduced glutathione in the form of GSHMEE, a membrane-permeable ester of glutathione, in the culture medium (**Fig 3B**). As reported above, in the absence of GSHMEE supplementation, *E4* neutrophils displayed reduced survival over 24h compared to *E3* neutrophils (**Fig 1E-F**). Remarkably, GSHMEE supplementation was sufficient to completely rescue the survival of *E4* neutrophils to the level of their *E3* counterparts (**Fig 3C**). Importantly, while *E3* neutrophils also exhibited an increased half-life upon GSHMEE supplementation, this effect was modest compared to the benefit observed in *E4* neutrophils.

**Figure 3.**
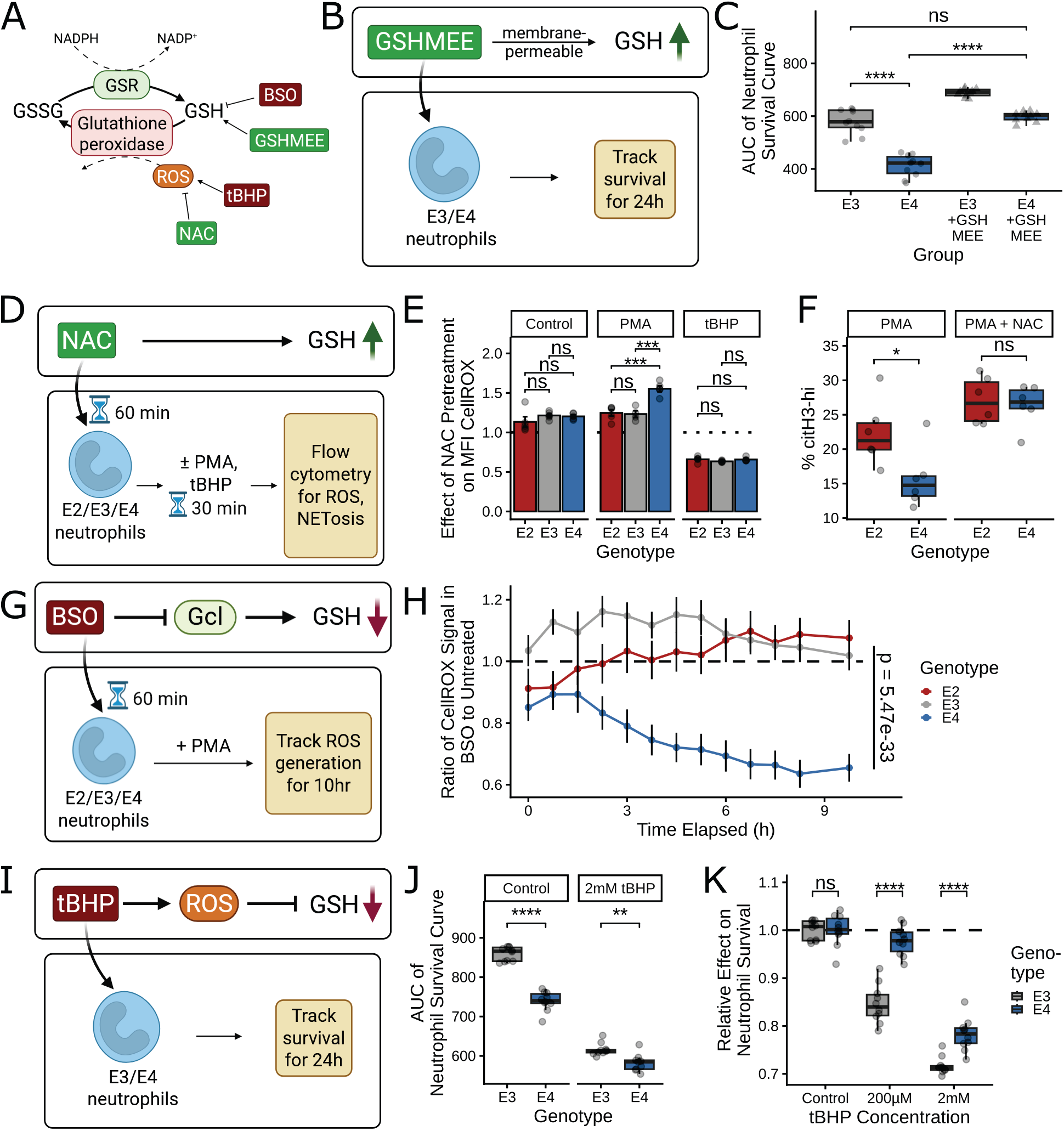
**A.** Schematic of different pharmacologic interventions that can be used to manipulate cellular GSH balance and redox state. **B.** Schematic of the GSH supplementation rescue approach. **C.** Area under the curve of *E3* and *E4* neutrophil viability treated with or without GSHMEE as tracked over 24 hours in a live-cell imaging system. **D.** Schematic of the NAC pretreatment rescue approach. **E.** Relative CellROX signal as measured by flow cytometry in *E2*, *E3*, and *E4* neutrophils with or without NAC preincubation. **F.** Fraction of *E2* and *E4* neutrophils with high citH3 expression as measured by intracellular flow cytometry with or without NAC preincubation. **G.** Schematic of the BSO inhibition approach. **H.** Time course of relative CellROX signal as measured in a live-cell imaging system in *E2*, *E3*, and *E4* neutrophils treated with or without BSO. **I.** Schematic of the tBHP stress approach. **J.** Area under the curve of *E3* and *E4* neutrophil viability treated with or without tBHP as tracked over 10 hours in a live-cell imaging system. **K.** Relative AUC of neutrophil survival curves in *E3* and *E4* neutrophils incubated with or without varying doses of tBHP. Data is normalized to the control condition for each genotype.

We further attempted to rescue the *E4* neutrophil functional defect with N-acetyl cysteine (NAC), a potent antioxidant (**Fig 3D**). By preincubating neutrophils with NAC, we sought to allow *E4* neutrophils to reestablish redox homeostasis and equilibrate their glutathione stores prior to introduction of a redox stressor. While NAC pretreatment increased oxidative burst after induction with PMA in all cells, the benefit was significantly greater in *E4* neutrophils than in their *E2* or *E3* counterparts, consistent with a model in which *E4* neutrophils are functionally constrained by redox imbalance (**Fig 3E**). Importantly, we saw no such differential effect in the absence of PMA nor upon treatment with a saturating dose of exogenous ROS in the form of tert-butyl hydroperoxide (tBHP), an important control to differentiate intrinsic ROS buildup via oxidative burst from cell-extrinsic sources of ROS stress. We additionally measured NETosis capacity in NAC-pretreated cells, finding that while *E4* neutrophils displayed reduced capacity for NETosis relative to *E2* neutrophils, preincubation with NAC fully rescued this phenotype (**Fig 3F**). These data reveal that restoring redox homeostasis by providing a bolus of reduced glutathione or countering cell-intrinsic ROS rescues the functional defects of *E4* neutrophils.

Having found that *E4* neutrophil functional defects could be rescued by amelioration of redox imbalance, we next asked whether *E4* neutrophils are uniquely vulnerable to redox stressors. To this end, we preincubated bone marrow neutrophils isolated from *E2*, *E3*, and *E4* mice with buthionine sulfoximine (BSO) prior to inducing oxidative burst with low-dose PMA (**Fig 3G**). BSO is an inhibitor of glutamate-cysteine ligase (Gcl), the rate-limiting enzyme in *de novo* glutathione synthesis. If cells depend on *de novo* synthesis to maintain homeostasis, BSO should inhibit their oxidative burst. Our previous metabolomic profiling suggested this is the case for *E4* neutrophils, which appear to rely on an expanded GSH pool to compensate for their defects in glutathione regeneration (**Fig S2C-D**). Consistent with this, while BSO pretreatment had little effect on *E2* and *E3* neutrophils, *E4* neutrophils pretreated with BSO exhibited a rapid and robust decline in oxidative burst relative to their untreated counterparts (**Fig 3H**). These data support a model in which *E4* neutrophils, but not *E2* or *E3* neutrophils, are especially dependent on *de novo* glutathione synthesis for maintenance of redox balance.

Finally, we sought to assess neutrophil survival upon exposure to exogenous redox stress by directly introducing tBHP to their culture medium (**Fig 3I**). Our prior data had revealed that *E4* neutrophils show markedly reduced survival *ex vivo* relative to *E2* neutrophils (**Fig 1E-F**). Critically, while supraphysiological tBHP levels impaired survival in both genotypes, *E4* neutrophils remained significantly more vulnerable than *E3* cells (**Fig 3J**). Furthermore, whereas mild tBHP treatment reduced *E3* neutrophil viability, it had no additional impact on *E4* neutrophils; this suggests that *E4* neutrophil survival is already limited by baseline redox stress, rendering them insensitive to further low-dose provocation (**Fig 3K**). Collectively, GSHMEE supplementation established that the *E4* neutrophil survival deficit is driven by lower glutathione availability; NAC rescue of oxidative burst and NETosis demonstrated that the observed functional impairment reflects cell-intrinsic ROS accumulation rather than extrinsic stress; BSO hypersensitivity revealed that *E4* neutrophils are exquisitely dependent on *de novo* glutathione synthesis as a compensatory mechanism; and differential tBHP susceptibility confirmed that *E4* neutrophils have a lower threshold for redox-induced cell death. Together, these experiments demonstrate that impaired redox balance underlies the functional and survival deficits observed in *E4* neutrophils.

### Dysregulated chromatin organization and reduced transcript stability repress Gsr expression in *APOE4* neutrophils

We next sought to determine the mechanisms underlying repressed Gsr function in *E4* neutrophils. Our single-cell and bulk RNA-seq analyses had identified reduced *Gsr* transcript levels in *E4* neutrophils. To validate this, we performed qPCR on RNA isolated from neutrophils from *E2*, *E3*, and *E4* mice, confirming that *E4* neutrophils exhibited an 80% reduction in *Gsr* transcript levels relative to *E2* or *E3* neutrophils (**Fig S3A**). We reasoned that such repression was most likely caused either by chromatin-based events or by altered stability of *Gsr* transcripts. To explore the first possibility, we performed ATAC-seq on neutrophils from *E2*, *E3*, and *E4* mice, finding that the *Gsr* gene body was among the most differentially accessible regions genome-wide between *E2*/*E3* and *E4* neutrophils (**Fig S3B**), with accessibility in the promoter and in an intronic peak between exons 1 and 2 almost entirely abolished in *E4* cells (**Fig S3C-D**). We performed motif analysis to identify potential transcription factors or DNA remodeling factors that might be responsible for this phenotype, nominating CTCF as the strongest candidate with overrepresented cognate sites in peaks with altered accessibility between *E2* and *E4* neutrophils (**Fig S3E**).

CTCF is well-described for its role in enforcing the three-dimensional conformation of chromatin by marking insulators, the boundaries of topologically associating domains (TADs)^38^. Our finding that *E4* neutrophil accessibility was most defined by alterations in CTCF binding sites therefore led us to hypothesize that shifts in chromatin conformation may be the primary cause of the *Gsr* transcriptional defect. To test this, we first sought to determine whether CTCF binding to the genome was indeed modified in *E4* neutrophils with cleavage under targets and release using nuclease (CUT&RUN), a method that sensitively profiles the genome-wide positioning of a transcription factor or chromatin modification of interest within the native cellular context. We performed CUT&RUN on *E2* and *E4* neutrophils using antibodies targeting CTCF, H3K4me3 as a readout of transcriptionally active chromatin, and an IgG control (**Fig S3F**). This revealed that *Gsr* exhibited highly differential H3K4me3 profiles by CUT&RUN, with the promoter and the intronic peak both exhibiting ∼75% depletion of H3K4me3 deposition in *E4* neutrophils, supporting a model in which chromatin-based dysregulation underlies the transcriptional repression of *Gsr* (**Fig S3G-H**). We likewise observed a strong reduction in CTCF occupancy across the gene body (**Fig S3I**) and at the *Gsr* 3’ UTR (**Fig S3J**) in *E4* neutrophils, consistent with our ATAC-seq motif analysis.

Having observed that CTCF binding is altered in *E4* neutrophils, we next sought to determine whether this manifests in dysregulated chromatin conformation and TAD boundaries. We addressed this question with Micro-C, a technique that involves proximity ligation of native chromatin followed by micrococcal nuclease digestion and sequencing. If two distal regions of the genome are physically brought together as part of a loop, TAD, or compartment, they will be ligated and sequenced together on the same read, allowing the three-dimensional conformation of the genome to be directly assessed. We generated high-quality Micro-C profiles of neutrophils from *E2* and *E4* mice and called compartments, TADs, and loops in each sample. In keeping with our prior data, we found that the TAD containing *Gsr* was markedly eroded in *E4* neutrophils relative to *E2* neutrophils (**Fig S3K**). We performed a similar analysis in an unbiased manner by computing pairwise p-values between normalized *E2* and *E4* contact maps for every detected chromatin contact. Across the entirety of chromosome 8, all loci with altered looping between *E2* and *E4* were concentrated around *Gsr* (**Fig S3L**), concordant with changes in chromatin conformation contributing to the *Gsr* transcriptional defect observed in *E4* neutrophils. Interestingly, while *Gsr* is in a euchromatic region, we noted that heterochromatic loci were significantly overrepresented among regions with differential looping dynamics between *E2* and *E4* (**Fig S3M**). Taken together, these findings support a model in which *APOE4* disrupts chromatin conformation in the region surrounding the *Gsr* locus, interferes with chromatin accessibility and deposition of activating histone modifications such as H3K4me3, and thereby leads to repression of *Gsr* transcription.

Finally, we asked whether post-transcriptional regulation could also contribute to reduced levels of *Gsr* transcripts in *E4* neutrophils. We thus surveyed mRNA stability by performing RNA-seq on *E2*, *E3*, and *E4* neutrophils treated with a time course of the transcriptional inhibitor actinomycin D. This revealed that *Gsr* transcripts were strongly destabilized in *E4* relative to *E2* or *E3* neutrophils, with only ∼25% of *Gsr* transcripts remaining in *E4* cells after 4 hours of actinomycin D treatment compared to ∼65% in *E2* and *E3* cells (**Fig S3N-O**). Therefore, we conclude that the defect in *Gsr* mRNA levels in *E4* neutrophils results from two mechanisms acting in concert: transcription is repressed by chromatin-based mechanisms involving disrupted DNA looping and accessibility, while transcripts that are formed are also more destabilized.

To determine the impact of these chromatin-based and post-transcriptional changes on Gsr protein levels, we performed tandem mass tag (TMT) proteomics on neutrophils isolated from *E2*, *E3*, and *E4* mice. Consistent with our expectations, we found that Gsr protein levels were significantly reduced in *E4* neutrophils (**Fig S3P**). However, the magnitude of this effect was moderate (∼15%) when compared to the effect on RNA levels (∼80%), suggesting that translational or post-translational compensation was taking place. We thus conclude that gene expression alterations of *Gsr* modestly contribute to the cellular redox defects observed in *E4* neutrophils but do not fully explain them. This discrepancy led us to hypothesize that enzyme-regulatory factors may be the primary determinant of suppressed Gsr function in these cells; we therefore sought to identify such a mechanism.

### Elevated intracellular copper inhibits Gsr enzymatic function in *APOE4* neutrophils

We first considered that oxidation of Gsr itself might regulate its function directly. However, *in vitro* reconstitution assays combining recombinant human GSR with its substrates and tracking NADPH consumption over time demonstrated that GSR activity was unaffected by exposure to highly oxidizing agents such as diamide, hypochlorite, or tBHP (**Fig S4A**). We next considered a model in which direct binding of APOE to Gsr might lead to its inhibition. However, quantitative western blotting demonstrated that an average murine neutrophil contains approximately 3×10^6^ molecules of Gsr but only ∼100 molecules of APOE–over four orders of magnitude lower, making a direct binding mechanism stoichiometrically improbable (**Fig S4B**). Finally, we considered whether differential Gsr protein stability could contribute to altered function in *E4* neutrophils. However, this possibility was excluded by cycloheximide time course experiments demonstrating that Gsr stability exceeds that of the stable control, vinculin, and persists even under tBHP-induced oxidizing conditions (**Fig S4C-D**). We thus turned to our ATAC-seq data, reasoning that chromatin’s ability to remodel in response to metabolic stressors^39^ may enable us to unbiasedly identify the origin of this inhibition. Pathway analysis of peaks with differential accessibility between *E2* and *E4* neutrophils in our ATAC-seq data identified multiple genes involved in metal ion transport to be much more accessible in *E4* neutrophils (**Fig 4A, Fig S4E**). To confirm this finding, we reexamined our TMT proteomics of *E2*, *E3*, and *E4* neutrophils, identifying levels of the critical cytosolic copper chaperones Ccs and Atox1 as well as the endolysosomal copper transporter Slc31a2 to be significantly altered in *E4* neutrophils (**Fig S4F**). We viewed heavy metals as compelling candidates based on three lines of evidence in the literature. First, several heavy metal species are known to be enriched in the brains of Alzheimer’s patients carrying the *APOE4* allele^40–42^, with potential ramifications for myeloid cell function^43^. Second, prior work has demonstrated a role for *APOE4* in disrupted copper homeostasis *in vitro* in astrocytes^44^. Finally, Gsr has been shown to be inhibited by heavy metal ions such as copper and zinc^45,46^. Combined with our ATAC-seq and proteomics data, these two observations raised the possibility that *E4* neutrophils may contain higher levels of a heavy metal that represses Gsr function.

**Figure 4.**
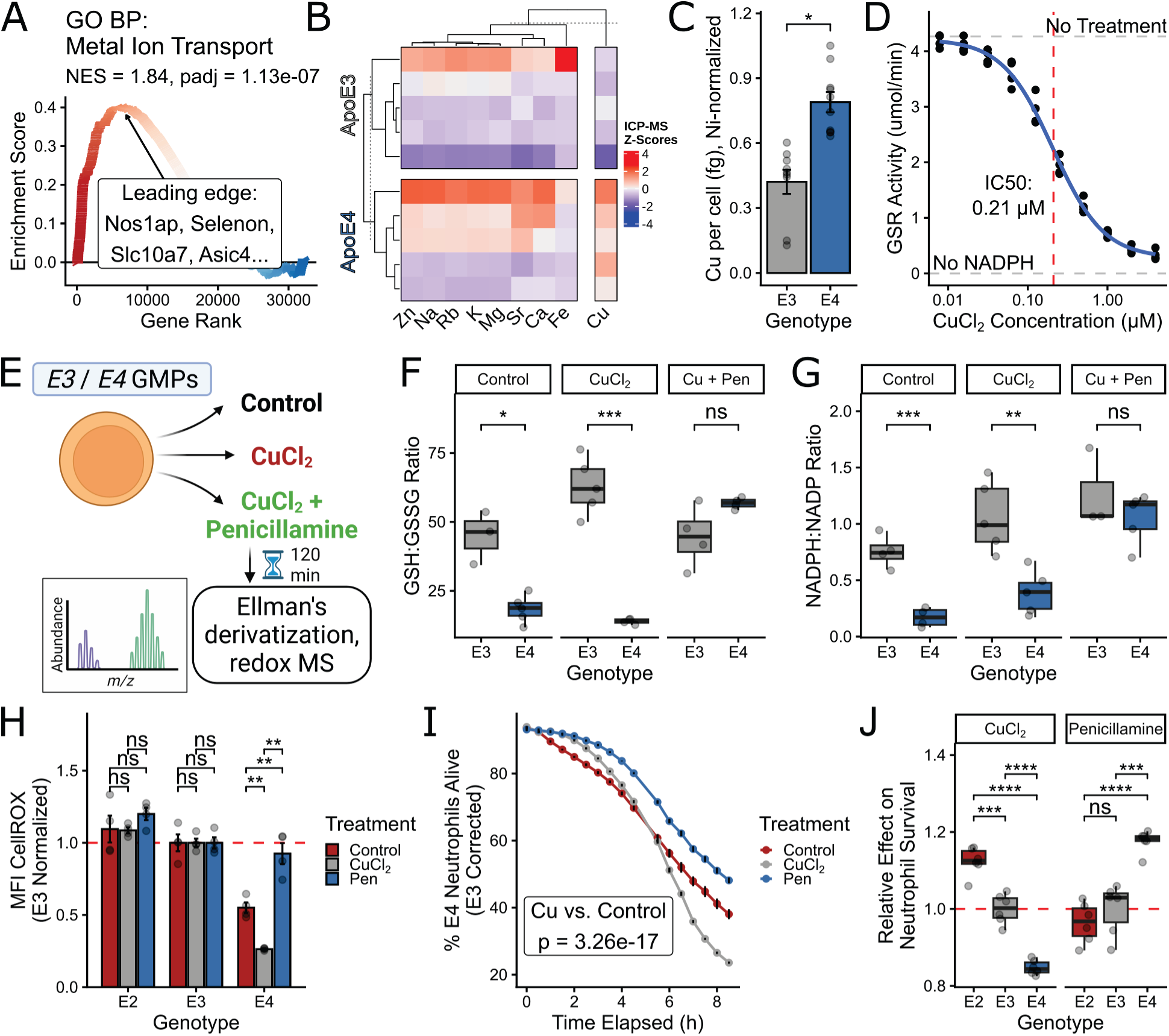
**A.** Gene set enrichment analysis score of the “metal ion transport” GO term from ATAC-seq peaks, showing enrichment in *E4* neutrophils. **B.** Heatmap of the elemental profiles of *E3* and *E4* neutrophils as measured by ICP-MS. **C.** Cu content in *E3* and *E4* neutrophils as measured by ICP-MS, normalized to nickel content as an input control. **D.** Activity of recombinant human GSR in a reconstitution system with varying concentrations of CuCl2. Dotted lines at top and bottom represent activity in the absence of either CuCl2 (top) or the essential cofactor NADPH (bottom). **E.** Schematic of the metabolic perturbation experiment. **F-G.** GSH:GSSG and NADPH:NADP+ ratios in *E3* and *E4* GMPs treated with or without CuCl2 and penicillamine, as quantified by redox-sensitive mass spectrometry. **H.** Relative CellROX signal as measured by flow cytometry in *E2*, *E3*, and *E4* neutrophils treated with or without CuCl2 or penicillamine. All MFI values are normalized to the *E3* average for that condition. **I.** Time course of *E4* neutrophil viability cultured with or without CuCl2 or penicillamine, normalized to the viability of *E3* neutrophils in the same conditions. **J.** Relative area under the curve of *E2*, *E3*, and *E4* neutrophil survival over 24h upon incubation with or without CuCl2 or penicillamine.

To determine if this was the case, we subjected neutrophils isolated from *E3* and *E4* mice to inductively coupled plasma mass spectrometry (ICP-MS), a technique that sensitively measures the levels of individual elements in a sample. While most metals, including zinc, sodium, rubidium, potassium, magnesium, strontium, calcium, and iron, were not significantly elevated in *E4* neutrophils, we observed an ∼80% increase in intracellular copper (Cu) levels in *E4* neutrophils relative to their *E3* counterparts (**Fig 4B-C**). Notably, this is congruent with the alterations in abundance of copper-related proteins in *E4* neutrophils described above (**Fig S4F**), as Slc31a2 and Atox1 are expected to be upregulated while Ccs is expected to be downregulated in response to higher cellular copper influx^47–51^. To determine if such an increase could have biochemical consequences, we performed *in vitro* reconstitution assays combining recombinant human GSR with its substrates and assessed enzymatic activity as a function of increasing copper levels. We observed that copper is a highly potent inhibitor of Gsr with an IC_50_ of ∼0.21µM (**Fig 4D**). Our ICP-MS measurements place the total concentration of copper in *E3* and *E4* neutrophils at 26µM and 47µM, respectively, supporting a physiologically relevant regime for enzyme inhibition. While direct evaluation is difficult as nearly all copper in the cell is sequestered by metalloproteins^52–54^, such an increase is consistent with a role for elevated copper in regulating Gsr in *E4* neutrophils.

To definitively determine whether elevated intracellular copper levels regulate Gsr function in *E4* neutrophils, we used penicillamine, a clinically approved copper chelating agent, to assess whether we could rescue neutrophil phenotypic defects through removal of excess copper. We generated a sufficient number of cells for these studies by engineering conditionally immortalized granulocyte-monocyte progenitors (GMPs)^55,56^ from the bone marrow of *E3* and *E4* mice. These GMPs can be expanded indefinitely in culture before inducible differentiation to either neutrophils or macrophages (**Fig S4G-I**). We treated these *E3* and *E4* GMPs with CuCl_2_ with or without penicillamine for 2 hours before measuring cellular GSH:GSSG and NADPH:NADP^+^ ratios by redox-sensitive mass spectrometry (**Fig 4E**). Consistent with our findings in neutrophils harvested directly from murine bone marrow, we found that *E4* GMPs had a lower GSH:GSSG ratio than their *E3* counterparts (**Fig 4F**). Strikingly, while treatment with CuCl_2_ had no effect on *E3* GMPs, it significantly reduced the GSH:GSSG ratio of *E4* GMPs even further (**Fig 4F**). Moreover, the addition of penicillamine, even in the context of CuCl_2_ treatment, completely rescued *E4* GMPs, raising the GSH:GSSG ratio of these cells to match that of *E3* GMPs (**Fig 4F**). We observed similar results for the state of the NADPH pool: at rest, the NADPH:NADP^+^ ratio was decreased in *E4* GMPs compared to *E3* GMPs, but addition of penicillamine rescued these metabolic alterations completely (**Fig 4G**). We thus conclude that intracellular copper strongly inhibits Gsr in *E4* neutrophils and that this can be counteracted by copper chelation with penicillamine. We note that although penicillamine is primarily a copper chelator, it is also a weak zinc chelator^57^; however, our ICP-MS data revealed that zinc levels were unchanged in *E4* neutrophils, implicating copper modulation as the primary modifier of phenotype by penicillamine treatment. These data demonstrate that increased levels of copper in *E4* neutrophils repress Gsr activity, shifting the cellular glutathione pool toward increased oxidation and impairing neutrophil redox homeostasis.

To assess whether modulation of copper levels could also impact neutrophil function, we evaluated the ability of CuCl_2_ and penicillamine treatment to alter neutrophil oxidative burst and survival. We first isolated neutrophils from the bone marrow of *E2*, *E3*, and *E4* mice and treated them with either CuCl_2_ or penicillamine for 2 hours before flow cytometrically measuring extent of PMA-induced oxidative burst. We observed that while copper treatment exacerbated the defect in *E4* neutrophils, penicillamine treatment robustly rescued their function (**Fig 4H**). Notably, this treatment did not completely rescue *E4* neutrophils to the level of their *E2* or *E3* counterparts, potentially owing to its inability to reverse *Gsr* transcriptional repression and therefore in alignment with a model in which copper inhibition of Gsr is a major but not sole mediator of *E4* functional deficits. We additionally isolated neutrophils from the bone marrow of *E2*, *E3*, and *E4* mice and tracked their viability over 24 hours in the presence of either CuCl_2_ or penicillamine. We found that incubation with CuCl_2_ robustly accelerated the death of *E4* neutrophils while incubation with penicillamine had a strongly protective effect (**Fig 4I-J**). Intriguingly, *E2* neutrophils were resistant to cell death induced by CuCl_2_ relative to *E3* neutrophils, potentially suggesting altered kinetics of copper uptake or protection against downstream pro-death pathways. Taken together, these findings demonstrate that increased intracellular copper levels in *E4* neutrophils impair cellular functions and that this can be reversed pharmacologically via copper chelation therapy.

### *APOE4*-associated neutrophil dysfunction increases the susceptibility of mice to bacterial infection

Our findings thus far demonstrated that *E4* neutrophils are impaired *ex vivo*. We next sought to determine whether these functional impairments are also relevant in the organismal context. *E4* mice are known to display strong adaptive lymphocytic responses against chronic immune insults such as cancer or viral infection^4,5^; consequently, studying the contribution of neutrophils to immunity necessitates a model in which the role of adaptive immunity is relatively minimal. We therefore characterized the sickness phenotypes of *E3* and *E4* mice after intraperitoneal instillation with a sublethal dose of *E. coli* (**Fig 5A**). In this model, inflammation peaks at 24-48h post-infection (p.i.) and then resolves as the infection is cleared largely by the innate response^58^, permitting assessment of innate immunity in these mice prior to the initiation of an adaptive response. We measured several features at multiple timepoints in these mice, including bodyweight loss, copy numbers of *E. coli* genomes in blood, serum levels of the inflammatory marker C-reactive protein (CRP), and several behavioral phenotypes as measured by an open field test.

**Figure 5.**
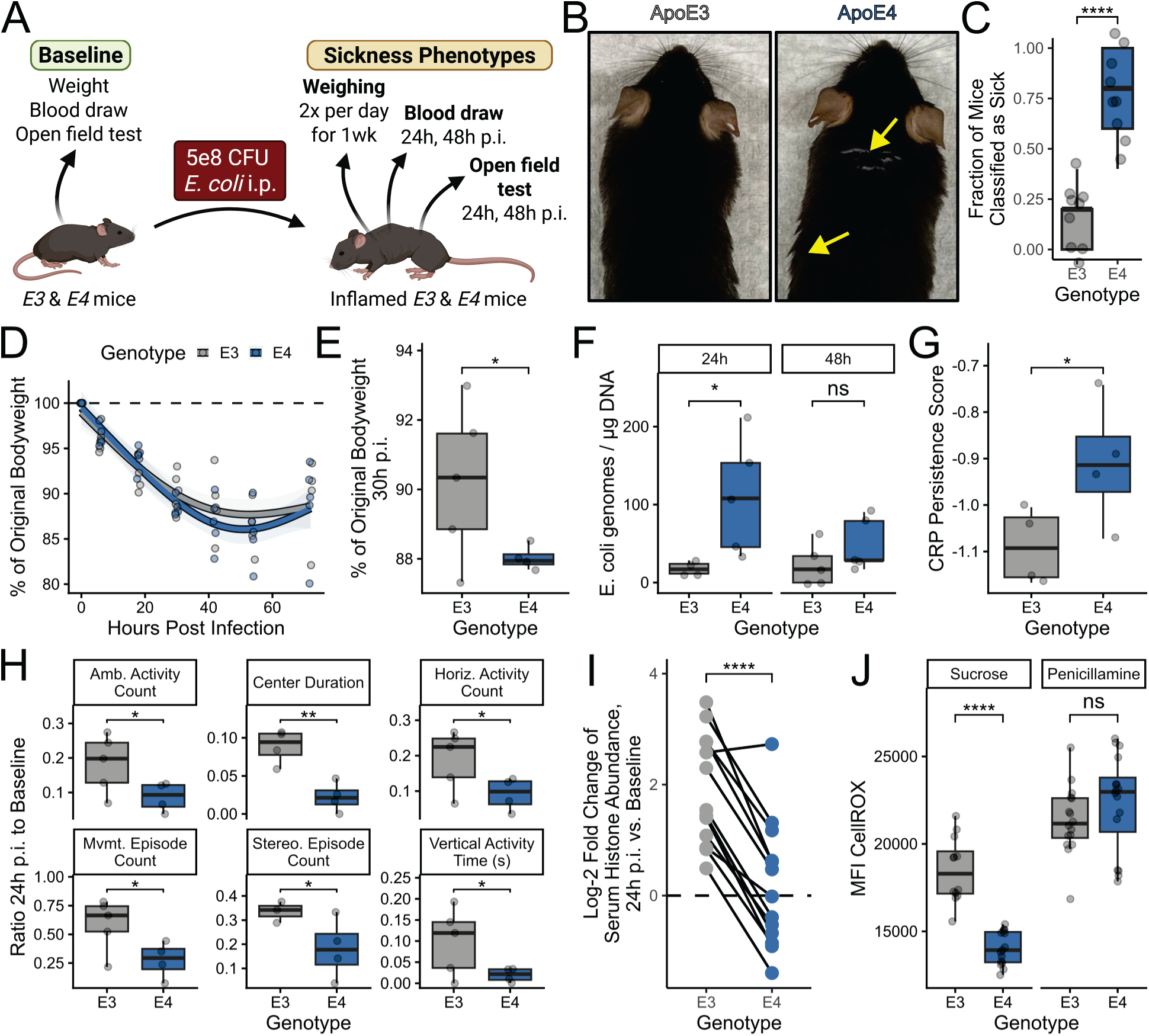
**A.** Schematic of the murine infection model. **B.** Representative images of *E3* and *E4* mice at 24h p.i. Note the increased piloerection in the *E4* mouse as indicated by yellow arrows. **C.** Quantification of single-blinded classification of mice as either sick or healthy by nine independent scorers. **D.** Relative weight loss of *E3* and *E4* mice after infection with *E. coli* over 3 days. **E.** Same as **D**, but at the 30h timepoint. **F.** Quantitation of *E. coli* genomes in circulating blood of *E3* and *E4* mice at 24h and 48h p.i., as measured by dPCR. **G.** Persistence of CRP in the serum of *E3* and *E4* mice from 24h to 48h p.i., normalized to pre-infection serum CRP levels. Persistence score is computed as ([CRP]_48_ - [CRP]_24_)/[CRP]_0_. **H.** Ratio from 24h p.i. to pre-infection of several behavioral phenotypes in *E3* and *E4* mice, as measured in an open field test. **I.** Paired plot of the change in abundance of all histone proteins in serum of *E3* and *E4* mice from baseline to 24h p.i. Positive fold change indicates that the protein becomes more abundant during infection. Each point represents a different histone protein. **J.** CellROX signal in neutrophils isolated from bone marrow of *E3* and *E4* mice treated with 5% sucrose alone or with 5% sucrose containing 40mM penicillamine.

Strikingly, we observed that *E4* mice displayed more severe sickness phenotypes than *E3* mice across all these dimensions. *E4* mice appeared visually sicker than their *E3* counterparts at 24h p.i. as determined by nine blinded examiners scoring for piloerection (**Fig 5B-C**), lost a significantly higher percentage of their bodyweight by 30h p.i. (**Fig 5D-E**), and had significantly higher bacterial titer 24h p.i. as assessed by dPCR detection of *E. coli* genomes in blood (**Fig 5F**). As has been previously observed^59,60^, *E4* mice produced lower absolute levels of CRP during the course of infection (**Fig S5A**); however, the relative amount of CRP persisting in circulation from 24h p.i. to 48h p.i. was significantly elevated in *E4* mice compared to their *E3* counterparts (**Fig 5G**). Finally, *E4* mice exhibited substantially worse sickness phenotypes in open field tests at 24h p.i. relative to pre-infection, including in ambulatory, horizontal, and vertical activity, movement and stereotypy episodes, and center duration, a proxy for anxiety^61,62^ (**Fig 5H, Fig S5B**). We profiled the serum of these mice at baseline, 24h p.i., and 48h p.i. to gain greater insight into these phenotypes, revealing that histone proteins^63^ were robustly enriched in the serum of *E3* mice 24h p.i. compared to that of *E4* mice (**Fig 5I**, **Fig S5C**). As NETosis releases histones into the extracellular space, this is congruent with decreased neutrophil abundance and NETosis capacity in *E4* mice. Similarly, we observed an increase in the levels of several proteins involved in thioredoxin metabolism and *de novo* glutathione synthesis in the serum of *E4* mice (**Fig S5D**), again in alignment with our findings that *E4* neutrophils rely on such pathways to compensate for their defects in Gsr function. Collectively, these data support a model in which *E4* mice exhibit impaired innate responses to immune insults, likely driven in part by defective neutrophil function and survival.

We next sought to rescue *E4* neutrophils at the organismal level through systemic penicillamine treatment. Thus, we supplied *E3* and *E4* mice with either sucrose alone or sucrose and high dose penicillamine in their drinking water for 14 days. We found that neutrophils from *E4* mice treated with penicillamine showed a total restoration in their capacity for oxidative burst (**Fig 5J**), entirely reversing the deficit observed in mice treated with only sucrose. However, we also observed a decrease in neutrophil abundance in the marrow of penicillamine-treated mice (**Fig S5E**), consistent with neutropenia being a well-established side-effect of penicillamine treatment^64,65^. We therefore conclude that sustained copper chelation at the systemic level can rescue neutrophil oxidative burst in *E4* mice.

### Human *APOE4* carriers display reduced neutrophil abundance and function

Having found that *APOE4* causes defective neutrophil survival and function in mice, we sought to assess neutrophil function in *APOE4* carriers in the context of human physiology and disease. To this end, we reanalyzed single-cell data of human melanoma metastases^66^, finding that neutrophils in *APOE4* carriers expressed lower levels of *GSR* (**Fig 6A**) and were transcriptionally depleted for pathways involved in phagocytosis and effector functions (**Fig 6B**). Next, to directly validate the copper and redox-associated mechanism in human neutrophils, we recruited a cohort of 23 healthy human donors at The Rockefeller University Hospital and drawing peripheral blood samples under an IRB-approved protocol. We used these samples to genotype individuals for their *APOE* variants, to quantify neutrophil abundance by CBC, and to isolate neutrophils for phenotypic and functional testing (**Fig 6C**). Consistent with our findings from UKBioBank, we found a trend toward reduced neutrophil frequency (p=0.08) in the blood of *APOE4* carriers relative to *APOE2* carriers or *APOE3* homozygotes (**Fig 6D**). We additionally observed reduced *GSR* transcript levels (**Fig 6E**), transcriptional depletion of pathways involved in ROS detoxification (**Fig S6A**), and an ∼80% increase in intracellular copper (**Fig 6F**) in neutrophils isolated from *APOE4* carriers relative to *APOE4* non-carriers, mirroring our findings in mouse neutrophils. Finally, we evaluated the ability of neutrophils from *APOE3* homozygotes or *APOE4* carriers to undergo oxidative burst. In keeping with our findings from murine models, neutrophils from *APOE4* carriers showed no difference in ROS levels relative to noncarriers at rest (**Fig S6B**) but displayed reduced ROS accumulation upon activation with PMA (**Fig 6G**, **Fig S6C**). These findings indicate that the *APOE4* variant in human neutrophils, like in murine neutrophils, causes functional impairment through a copper and redox-associated mechanism.

**Figure 6.**
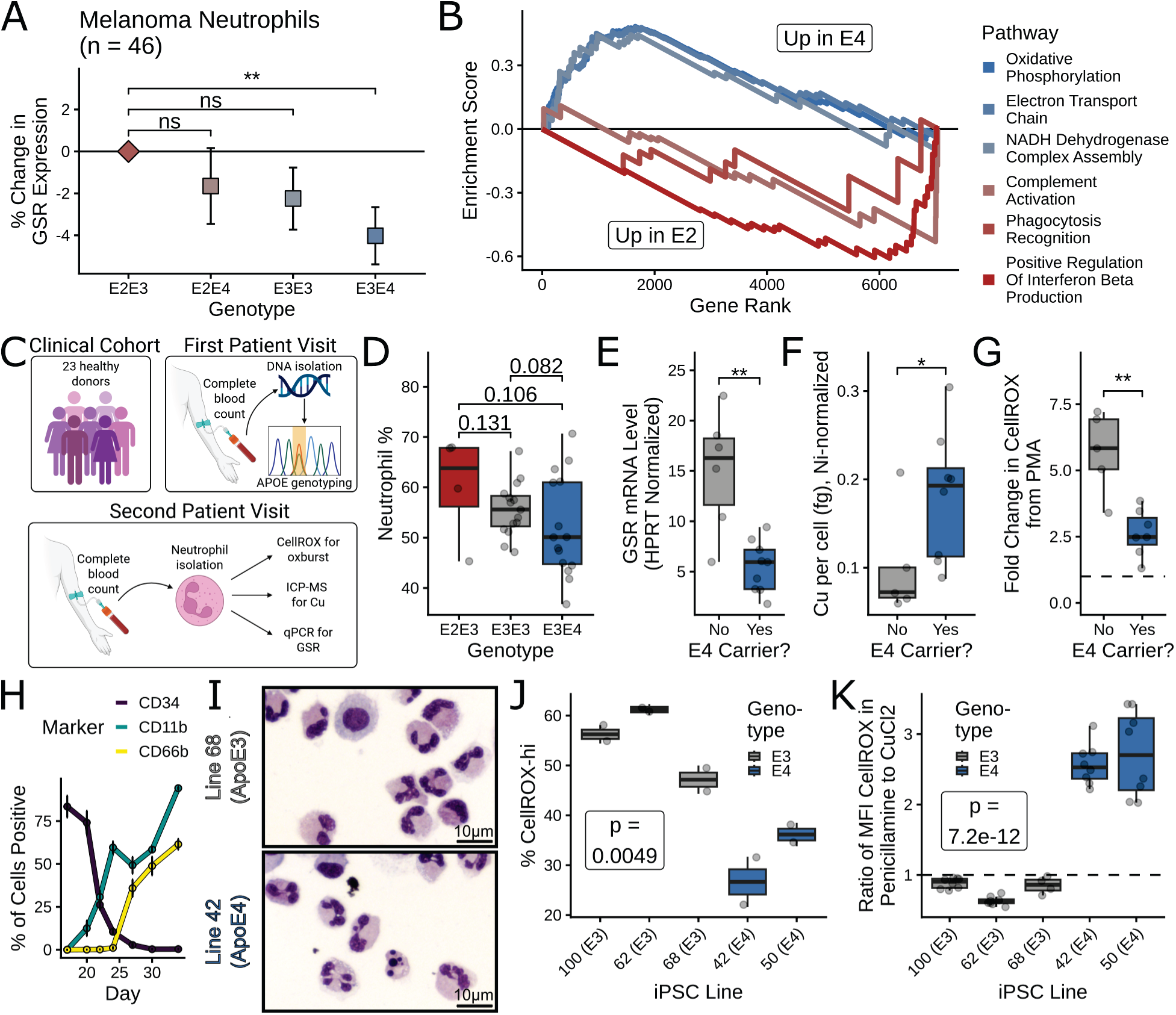
**A.** Relative GSR expression in single-cell data of infiltrating neutrophils in human melanoma patients, grouped by *APOE* genotype. **B.** Gene set enrichment analysis of human neutrophils in melanoma single-cell data, split by APOE2 or APOE4 carrier status. **C.** Schematic of the clinical cohort approach. **D.** Neutrophil abundance in peripheral blood collected from healthy human donors in the clinical cohort. **E.** GSR mRNA abundance in neutrophils isolated from peripheral blood collected from *APOE4* carriers and *APOE4* non-carriers in the clinical cohort. Data is normalized to HPRT1 mRNA levels for each sample. **F.** Cu content in neutrophils isolated from peripheral blood collected from *APOE4* carriers and *APOE4* non-carriers in the clinical cohort as measured by ICP-MS, normalized to nickel content as an input control. **G.** Fold change in CellROX MFI in PMA-induced neutrophils relative to uninduced neutrophils across *APOE4* carriers and *APOE4* non-carriers in the clinical cohort. **H.** Time course of the expression of neutrophil markers in iNeutrophils as measured by flow cytometry. CD34 marks multipotent hematopoietic progenitors while CD11b and CD66b mark mature neutrophils. **I.** Representative Giemsa stains of iNeutrophils from two isogenic lines. Note the characteristic multilobulated appearance of the nuclei. **J.** Percentage of iNeutrophils staining in the top fraction of CellROX positivity as measured by flow cytometry. **K.** CellROX signal in iNeutrophils treated with CuCl2 alone or CuCl2 and penicillamine.

Taken together, our analyses of biobanks, prior data, and our healthy human cohort suggest that *APOE4* human neutrophils are similar to murine *E4* neutrophils with respect to functional defects. To further discern a causal role for *APOE4* in regulation of human neutrophil function, we acquired human induced pluripotent stem cells (iPSCs) homozygous for either *APOE3* or *APOE4* and differentiated them to neutrophils (henceforth referred to as iNeutrophils, to distinguish them from native neutrophils) (**Fig S6D**). Importantly, these iPSC lines were generated by homozygous knock-in of *APOE4* into an *APOE3*/*APOE3* donor and then by homozygous knock-in of *APOE3* into the *APOE4*/*APOE4* sublines to produce revertants; consequently, these iNeutrophils are entirely isogenic aside from their *APOE* variants. We verified that iNeutrophils were phenotypically neutrophilic based on surface expression of the human neutrophil markers CD11b and CD66b as well as loss of the hematopoietic stem cell marker CD34 (**Fig 6H**). Additionally, cytological analysis confirmed that iNeutrophils possessed multilobulated nuclei, a hallmark feature of the lineage (**Fig 6I**). Finally, similar to native neutrophils, iNeutrophils could undergo oxidative burst upon PMA treatment as assessed by CellROX staining (**Fig S6E**).

We next compared the oxidative burst capacity of *APOE3* and *APOE4* iNeutrophils; mirroring the deficit seen in *E4* murine neutrophils, *APOE4* iNeutrophils displayed weaker oxidative burst relative to *APOE3* iNeutrophils (**Fig 6J**). Moreover, in keeping with findings from murine neutrophils, this defect was exacerbated by pretreatment of iNeutrophils with CuCl_2_ and rescued by pretreatment with penicillamine (**Fig 6K**). These findings support a model in which the *APOE4* variant impairs human neutrophil function through a mechanism that is mediated in part by intracellular copper. Collectively, our findings in both native neutrophils isolated from healthy human donors and in iNeutrophils derived from otherwise isogenic *APOE*-variant iPSC lines demonstrate that human neutrophils, like murine neutrophils, are functionally impaired by the *APOE4* variant and that copper chelation can partially rescue these deficits.

## DISCUSSION

Human variants of *APOE* have been increasingly recognized as potent modulators of the immune response to diverse conditions, ranging from metastasis to SARS-CoV-2 infection to AD. However, general mechanisms by which these variants exert their effects remain largely elusive. In this study, we demonstrate that the *APOE4* isoform impairs neutrophil survival and function. This is mediated by reduced activity of Gsr, the enzyme responsible for maintenance of a reduced cellular glutathione pool. We show that this reduced activity stems from elevated intracellular copper, which enzymatically inhibits Gsr. The resulting defect in glutathione balance leads to redox dyshomeostasis, limiting neutrophil abundance and effector functions in both humans and mice and phenocopying the previously described *Gsr* knockout and G6PD-deficiency neutrophil states^36,37,67,68^. The organismal consequences of this neutrophil defect are profound: we demonstrate that *E4* mice exhibit increased susceptibility to bacterial infection and are characterized by greater weight loss, higher bacterial titer in circulation, and more severe sickness behavior. These findings are corroborated in human data, where analysis of human single-cell data as well as a healthy human donor cohort revealed that *APOE4* carriers harbor lower circulating neutrophil levels and impaired neutrophil function. Collectively, our work uncovers an unexpected route by which *APOE* variants influence innate immunity at steady-state, thereby poising the immune system for differential downstream responses to future stimuli.

Our identification of neutrophil dysfunction in *APOE4* carriers provides a potential explanation for the observation that *APOE4* associates with hyperinflammation relative to *APOE2* or *APOE3*: the adaptive immune systems of such individuals may be compensating for impaired innate immunity. We speculate that *APOE4*-associated hyperinflammation may therefore be a maladaptive response to a weakened innate immune system. More generally, this study may offer a unifying framework for understanding the role of *APOE4* in diverse pathologies. In AD, *APOE4* driving a weakened innate immune system may give rise to compensatory hyperinflammation in the brain that could promote neurodegeneration. Conversely, in melanoma, the *APOE4*-associated reduction in neutrophilic myeloid-derived suppressor cells^69^, a key determinant of immune responses in the tumor microenvironment, might explain improved survival outcomes in *APOE4* carriers.

A longstanding question in the field of human evolution is the reason for the relatively rapid increase in global abundance of the *APOE3* and *APOE2* variants. *APOE3* and *APOE2* first emerged ∼200kya and ∼80kya, respectively, concomitant with shifts away from hunter-gatherer communities and instead toward early farming and pastoralism. While both alleles display evidence of positive selective pressure over this timeframe^70^, the underlying selective agent responsible for this effect is unclear. Our work raises the possibility that this switch away from *APOE4* may have been evolutionarily adaptive for fighting pathogens, particularly bacteria and other zoonotic infections that would have been ascendant during the transition to a more agrarian lifestyle^71,72^. We therefore speculate that the ancestral *APOE4* allele may have been selected against during recent human evolution because of its negative impact on neutrophil effector function and survival, a feature that became increasingly maladaptive during zoonotic outbreaks.

Our data demonstrate that *APOE4* mediates its effects on Gsr function primarily through increased intracellular copper, a potent enzymatic inhibitor of Gsr, in *E4* neutrophils. The mechanism by which *APOE4* acts to promote copper accumulation remains open to future investigation. Three mechanisms strike us as most probable: (1) increased expression of a copper transporter, (2) differential internalization or recycling kinetics of a copper transporter, or (3) increased copper content in lipoprotein particles through direct binding to APOE^73–75^, facilitating its shuttling into the cell as a consequence of normal physiological processes. The first model is supported in part by our data demonstrating protein-level alterations of important copper chaperones and intracellular transporters in *E4* neutrophils. On the other hand, our finding that acute treatment of *E4* neutrophils with CuCl_2_–i.e., in the absence of lipoprotein particles–is sufficient to exacerbate their defects suggests that copper readily transfers into neutrophils on its own, possibly obviating the need for a lipoprotein particle shuttling step. Combining these observations with prior literature detailing roles for APOE in regulating endocytic trafficking^76,77^, we surmise that the most plausible mechanism may involve a combination of altered expression and differential trafficking kinetics of copper transporters to and from the plasma membrane. However, further work is needed to fully elucidate the mechanism underlying this phenotype.

While copper modulation appears to be the major cause of neutrophil dysfunction in *E4* carriers, our data also reveal that *E4* neutrophils exhibit a repressive epigenetic program characterized by disruption of chromatin topology and depletion of activating histone marks around the *Gsr* locus. Of note, these structural alterations in chromatin conformation are preferentially enriched in heterochromatic regions. Given recent work identifying a pathway by which APOE interacts with the nuclear lamina to regulate heterochromatin stability^78^, we postulate that a similar mechanism may control nuclear architecture at *Gsr* and other genomic loci. In the context of the interplay between *APOE* and several conditions associated with aging, such a model becomes particularly compelling, as destabilization of chromatin architecture over the lifetime of an organism could be a tempting explanation for the cumulative risk for diseases such as cancer and AD observed in *APOE4* carriers^79,80^.

Of interest, we identified several metabolic alterations that occur in *E4* neutrophils as a compensatory mechanism for redox impairment, including an increased total glutathione pool size and higher levels of the alternative antioxidants hypotaurine and betaine. However, the regulatory pathways responsible for this metabolic rewiring toward *de novo* glutathione synthesis remain unclear. Perhaps more provocative is the discrepancy between the severe loss of *Gsr* mRNA and the comparatively modest decrease in Gsr protein observed in *E4* neutrophils, suggesting the existence of a potent post-transcriptional compensatory program in these cells. While we cannot rule out a contribution from protein stability entirely, publicly available data^81^ as well as our own protein stability assays indicate that Gsr is a highly stable protein and has a half-life far in excess of the average lifetime of neutrophils. We therefore posit that translational compensation occurs via increased ribosomal recruitment to *Gsr* transcripts; further work is needed to confirm this mechanism and elucidate its machinery. Regardless, this finding raises the intriguing question of why *E4* neutrophils downregulate *Gsr* transcripts so robustly despite the relative lack of impact on protein levels. One possibility is that *Gsr* mRNA itself may exert secondary post-transcriptional effects that tune the inflammatory landscape. Future studies are needed to determine the contribution of such post-transcriptional functions to *APOE*-variant neutrophil phenotypes.

A key finding of our work is that *E4* neutrophil survival and function can be rescued pharmacologically with copper chelation. This presents the possibility that copper chelation might be a therapeutically tractable strategy for individuals carrying the *APOE4* allele, particularly for conditions already associated with *APOE*. Although chronic prophylactic use of penicillamine is hampered by significant side effects, including nephrotoxicity and autoimmunity^82–84^, our results may motivate the development of next-generation copper-selective chelators. More broadly, these findings reposition *APOE4* as a critical gatekeeper of copper homeostasis and redox biology in the innate immune system. Deciphering the copper-dependent inhibition of Gsr in *APOE4* carriers could provide an integrated paradigm linking cellular metabolic failure to the broad spectrum of diseases associated with the *APOE4* allele, with significant ramifications for further investigation and clinical insights.

## Limitations of the study

First, while we demonstrated a robust increase in intracellular copper levels paired with a marked reduction in Gsr activity in *E4* neutrophils, our data do not concretely establish a mechanistic link between the two. Although stoichiometric arguments as well as the lack of an increase in metalloproteins that might help to sequester copper are supportive of our claim, they do not constitute direct evidence. Functional evaluation will be required to establish whether the increase in copper in *E4* neutrophils is responsible for the inhibition of Gsr in these cells. Second, we do not explicitly identify the molecular basis for the increased copper content observed in *E4* neutrophils. Nonetheless, we describe three putative mechanisms by which this might occur and anticipate that future studies will clarify the contributions of each to this phenotype. Third, we did not consider potential heterogeneity in murine or human neutrophil populations. It may be that the redox defects we describe herein are more impactful in specific neutrophil subpopulations^85–87^, particularly in the context of the tumor microenvironment or infection; further work is needed to disentangle these factors. Finally, we did not evaluate the contribution of the *APOE4*-mediated redox impairment in the context of disease, necessitating future experiments aimed at rescuing redox defects in *E4* neutrophils or phenocopying redox impairment in *E3* neutrophils to determine the degree to which these factors play a determinative role in disease outcomes.

## Supporting information

Supplemental 1: Clinical Study Criteria Checklist

Supplemental 2: Clinical Study Demographics

## SUPPLEMENTAL FIGURES

**Figure S1.**
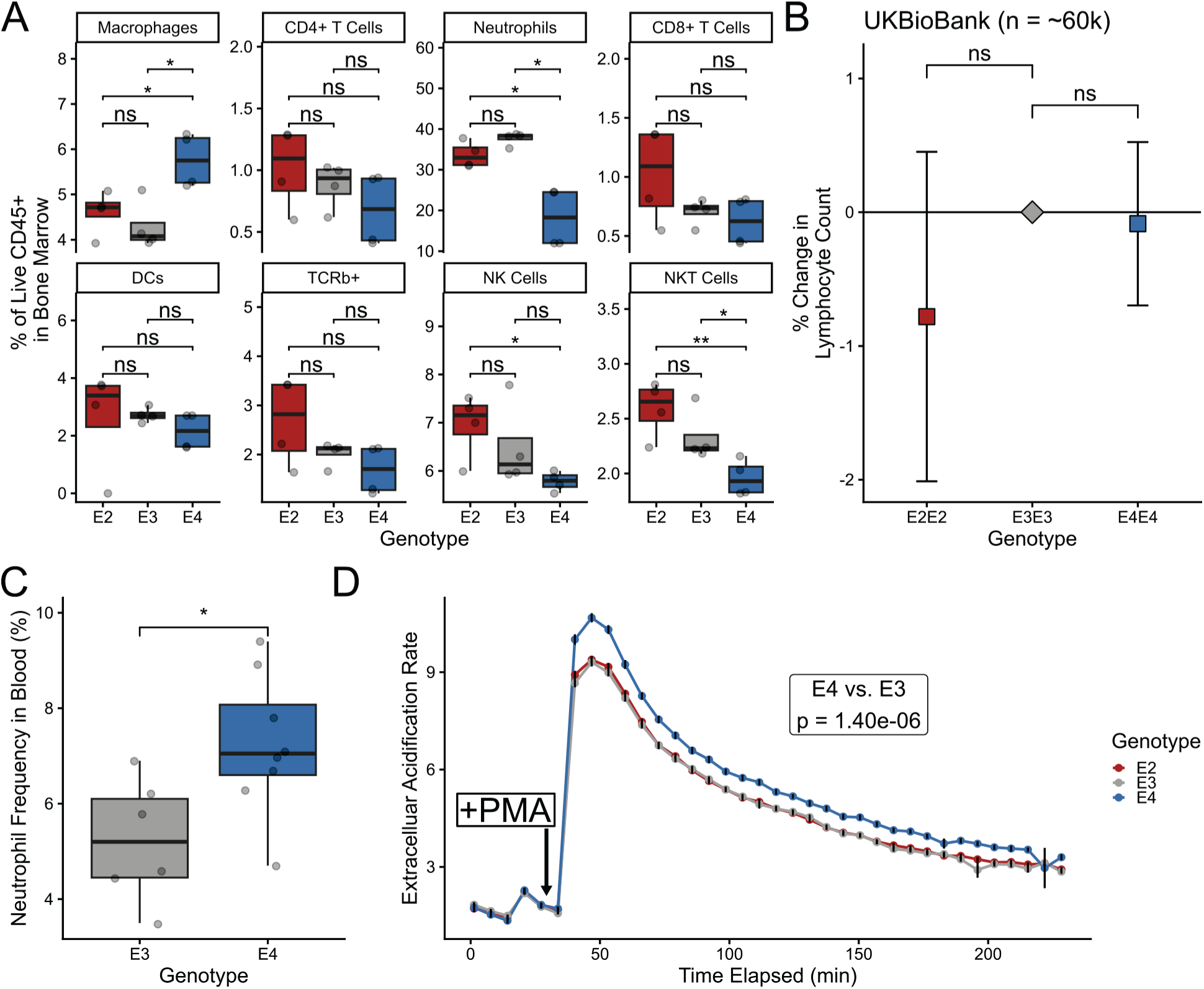
**A.** Frequencies of immune populations in *E2*, *E3*, and *E4* mouse bone marrow as determined by flow cytometry. **B.** Relative lymphocyte abundance in human blood across UKBioBank (n = ∼60k), grouped by *APOE* genotype. **C.** Frequency of neutrophils in peripheral blood of *E3* and *E4* mice. **D.** Time course of *E2*, *E3*, and *E4* neutrophil extracellular acidification rate (ECAR) before and after PMA injection as measured by a Seahorse system.

**Figure S2.**
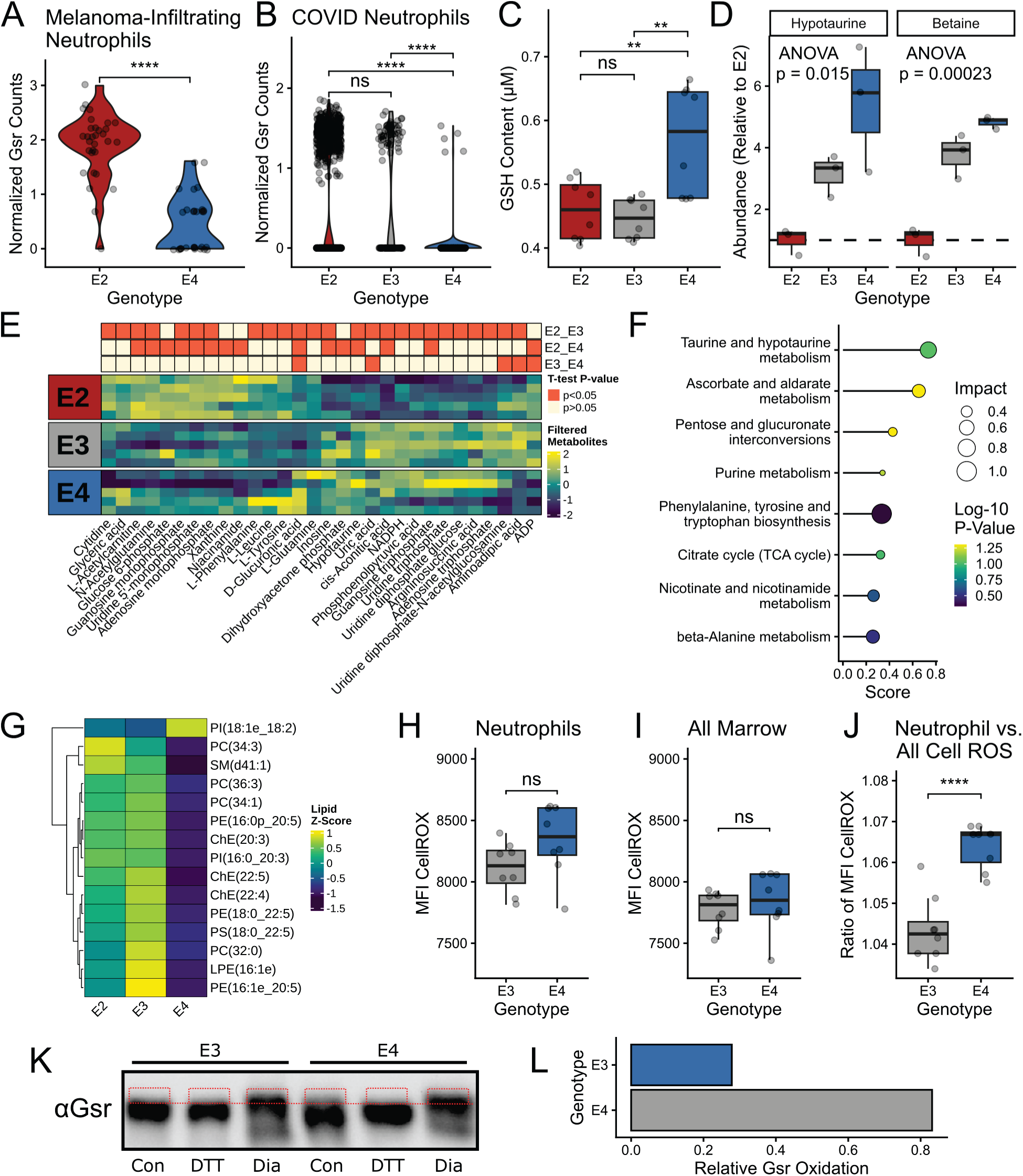
**A.** Normalized expression of Gsr in neutrophils in a single-cell dataset of tumor-infiltrating leukocytes in either *E2* or *E4* mice bearing YUMM1.7 melanoma tumors. **B.** Same as **A**, but for *E2*, *E3* or *E4* mice infected with mouse-adapted SARS-CoV-2. **C.** Glutathione content of *E2*, *E3*, or *E4* neutrophils as measured by a colorimetric assay. **D.** Relative abundance of the redox metabolites hypotaurine and betaine in *E2*, *E3*, or *E4* neutrophils as measured by mass spectrometry. Values are normalized to *E2* for each metabolite. **E.** Heatmap of all metabolites identified by mass spectrometry with significantly increased or decreased abundance between *E2*, *E3*, or *E4* neutrophils (n = 5/genotype). **F.** Metabolic pathway enrichment results from MetaboAnalyst. **G.** Heatmap of all lipids identified by mass spectrometry to be differentially abundant between *E2*, *E3*, and *E4* neutrophils. **H.** CellROX signal in neutrophils from *E3* and *E4* mice in the absence of PMA induction. **I.** Same as **H**, but for all bone marrow cells. **J.** Same as **H**, but plotting the ratio between neutrophil CellROX and all bone marrow cell CellROX for each genotype. **K.** AMS western blot for Gsr showing the upward gel shift in oxidized proteins. DTT lanes represent fully reduced protein; diamide lanes represent fully oxidized protein. **L.** Densitometric quantification of the areas of interest outlined on the gel in **K**.

**Figure S3.**
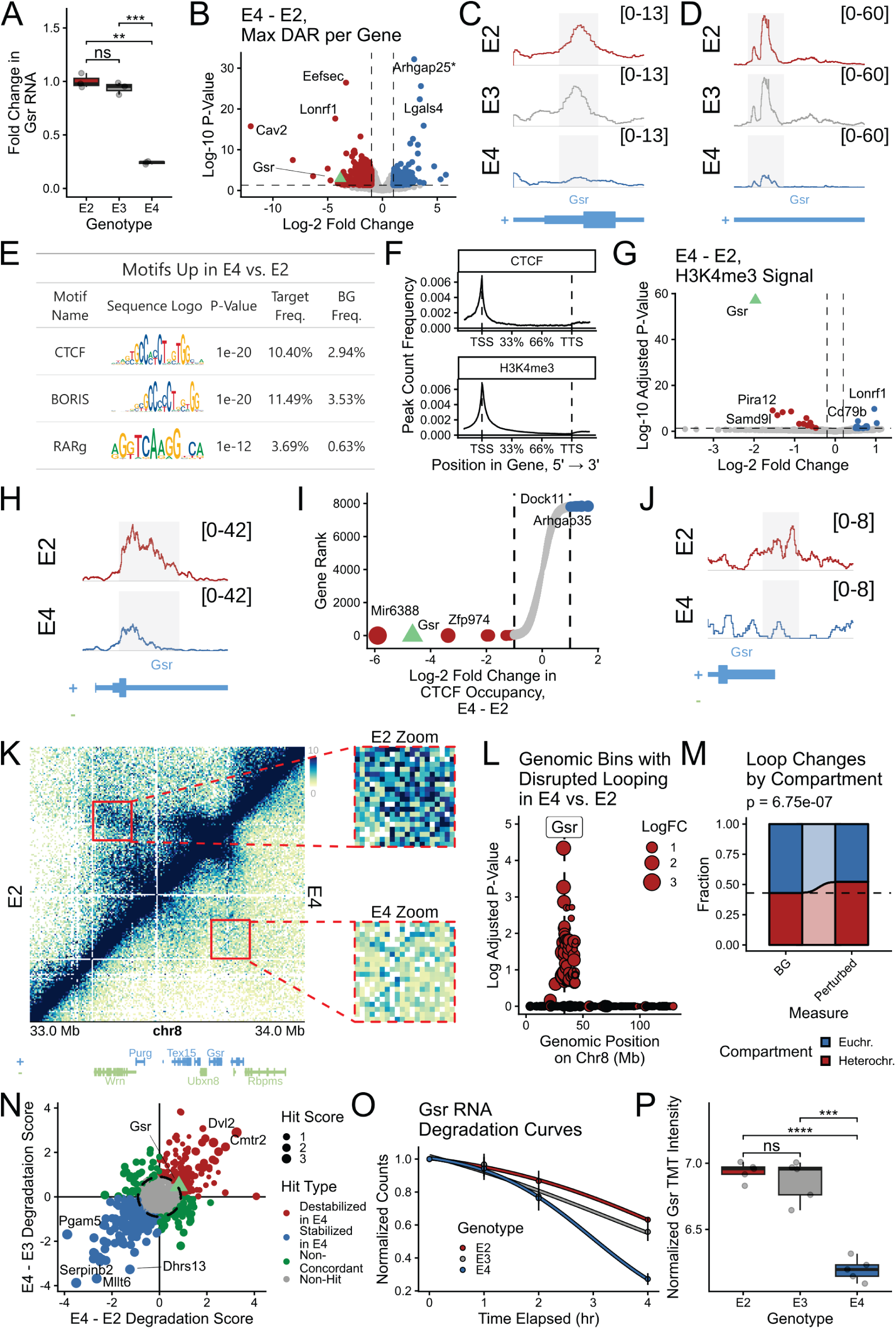
**A.** Relative expression of Gsr mRNA in *E2*, *E3*, and *E4* neutrophils as measured by qPCR. **B.** Volcano plot of differentially accessible regions by ATAC-seq in *E2* and *E4* neutrophils. Positive fold change reflects increased accessibility in *E4*. Asterisks denote peaks distal from the gene body. **C-D.** DNA accessibility tracks in *E2*, *E3*, and *E4* neutrophils at the Gsr promoter and at an intronic peak between exons 1 and 2. **E.** Top DNA motifs associated with differential accessibility in *E4* vs. *E2* neutrophils. Note that BORIS is a paralog of CTCF expressed primarily in the testes; their motifs are therefore very similar. **F.** CUT&RUN peak profiles for H3K4me3 and CTCF. Note that H3K4me3 and CTCF libraries yielded clear TSS enrichment and good reproducibility across replicates. **G.** Volcano plot of H3K4me3 signal from CUT&RUN at gene promoters in *E2* and *E4* neutrophils. Positive fold change reflects increased H3K4me3 deposition in *E4*. **H.** H3K4me3 signal in *E2* and *E4* neutrophils at the *Gsr* promoter. **I.** Ranking of the change in total CTCF deposition across the gene body between *E2* and *E4* neutrophils as measured by CUT&RUN. **J.** CTCF signal in *E2* and *E4* neutrophils at the *Gsr* 3’ UTR. **K.** Contact matrix generated by subjecting *E2* and *E4* neutrophils to Micro-C. Increased signal represents higher frequency of DNA-DNA proximity. The center of the plot shows a topologically associated domain encompassing the Gsr locus. **L.** Fold change and significance associated with 10kb genomic bins across chromosome 8 showing disrupted looping in *E4* neutrophils relative to *E2* neutrophils. All sites with significant alterations cluster around the Gsr locus. **M.** Fraction of regions with perturbed 3D chromatin structure in *E4* neutrophils relative to *E2* neutrophils in heterochromatic or euchromatic regions, compared to the distribution of such regions across the entire genome. **N.** Concordance between stability of mRNAs in *E4* neutrophils relative both to *E3* and *E2* as measured in an actinomycin D pulse RNA-seq experiment. A higher degradation score implies relative destabilization of the mRNA. **O.** Logistic decay curves fit to the measured *Gsr* stability data from actinomycin D pulse RNA-seq. **P.** Protein abundance of Gsr in *E2*, *E3*, and *E4* neutrophils as measured by TMT mass spectrometry.

**Figure S4.**
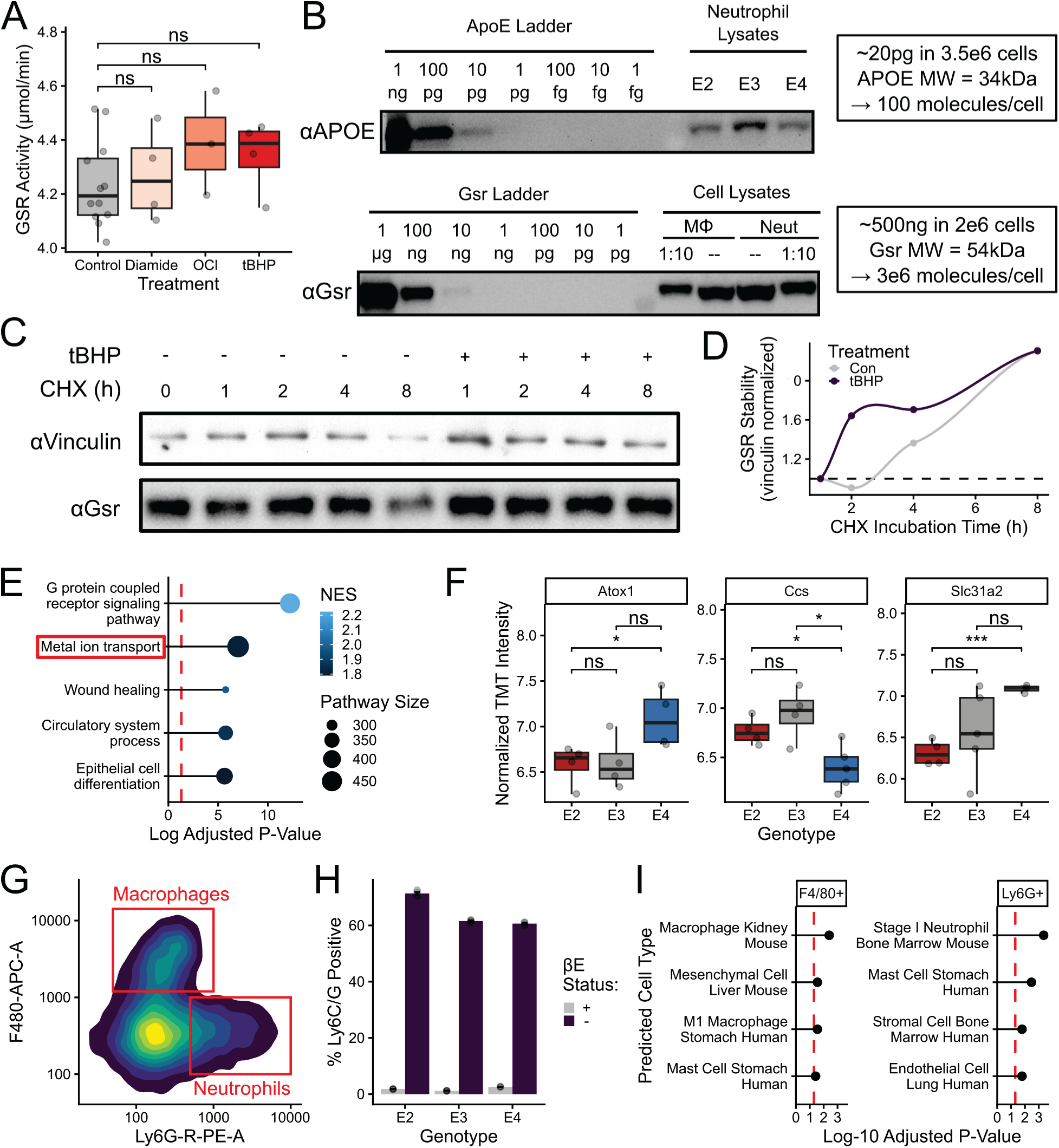
**A.** Enzymatic activity of recombinant human GSR in an *in vitro* reconstitution assay supplemented with or without the oxidizing agents diamide, hypochlorite, or tBHP. **B.** Quantitative western blots for both APOE and Gsr. A ladder of known amounts of recombinant protein is run at left, while lysates from known cell numbers are run at right. The relative intensities can be used to impute the number of molecules of each protein present per cell in the original sample. Abridged calculations are provided at right. **C.** Western blots of neutrophil lysates treated with or without tBHP and a time course of cycloheximide. **D.** Quantification of the western blot in **C**. **E**. Gene set enrichment analysis results from genes with more accessible ATAC-seq peaks in *E4* neutrophils relative to *E2* neutrophils. **F.** Protein abundance of several copper metabolism proteins in *E2*, *E3*, and *E4* neutrophils as measured by TMT mass spectrometry. **G.** Representative flow gating of GMPs after 6d differentiation in βE-free medium, showing clear neutrophil (Ly6G+) and macrophage (F4/80+) populations. **H.** Percentage of GMPs staining positive for Ly6C/G after 4d of culture in media containing or not containing βE. **I.** CellMarker2.0 predictions from RNA-seq of F4/80+ and Ly6G+ flow-sorted populations from differentiated conditionally immortalized GMPs, verifying that F4/80+ cells are macrophage-like and Ly6G+ cells are neutrophil-like.

**Figure S5.**
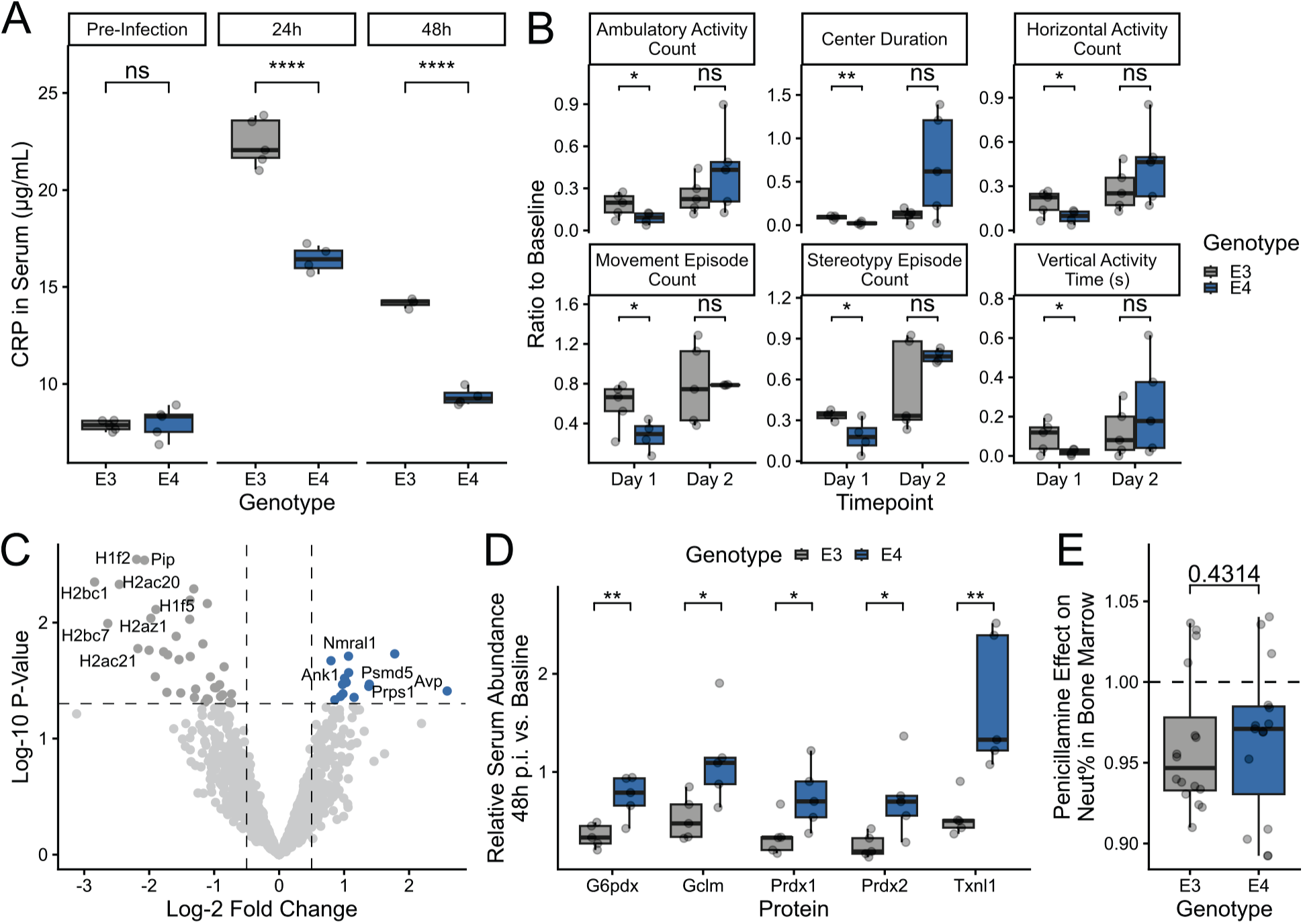
**A.** Concentration of CRP in serum of *E3* and *E4* mice pre-infection, 24h p.i., and 48h p.i. **B.** Behavioral sickness phenotypes of *E3* and *E4* mice at 24h p.i. and 48h p.i. **C.** Volcano plot of the change in serum proteome of *E3* and *E4* mice from baseline to 24h p.i. Positive fold change indicates that the protein becomes more abundant during infection in *E4* mice than in *E3* mice. **D.** Relative serum abundance of five thioredoxin- and glutathione-related proteins in *E3* and *E4* mice at 48h p.i., normalized to their baseline abundances. **E.** Relative effect of 14d penicillamine treatment on neutrophil abundance in the bone marrow of *E3* and *E4* mice.

**Figure S6.**
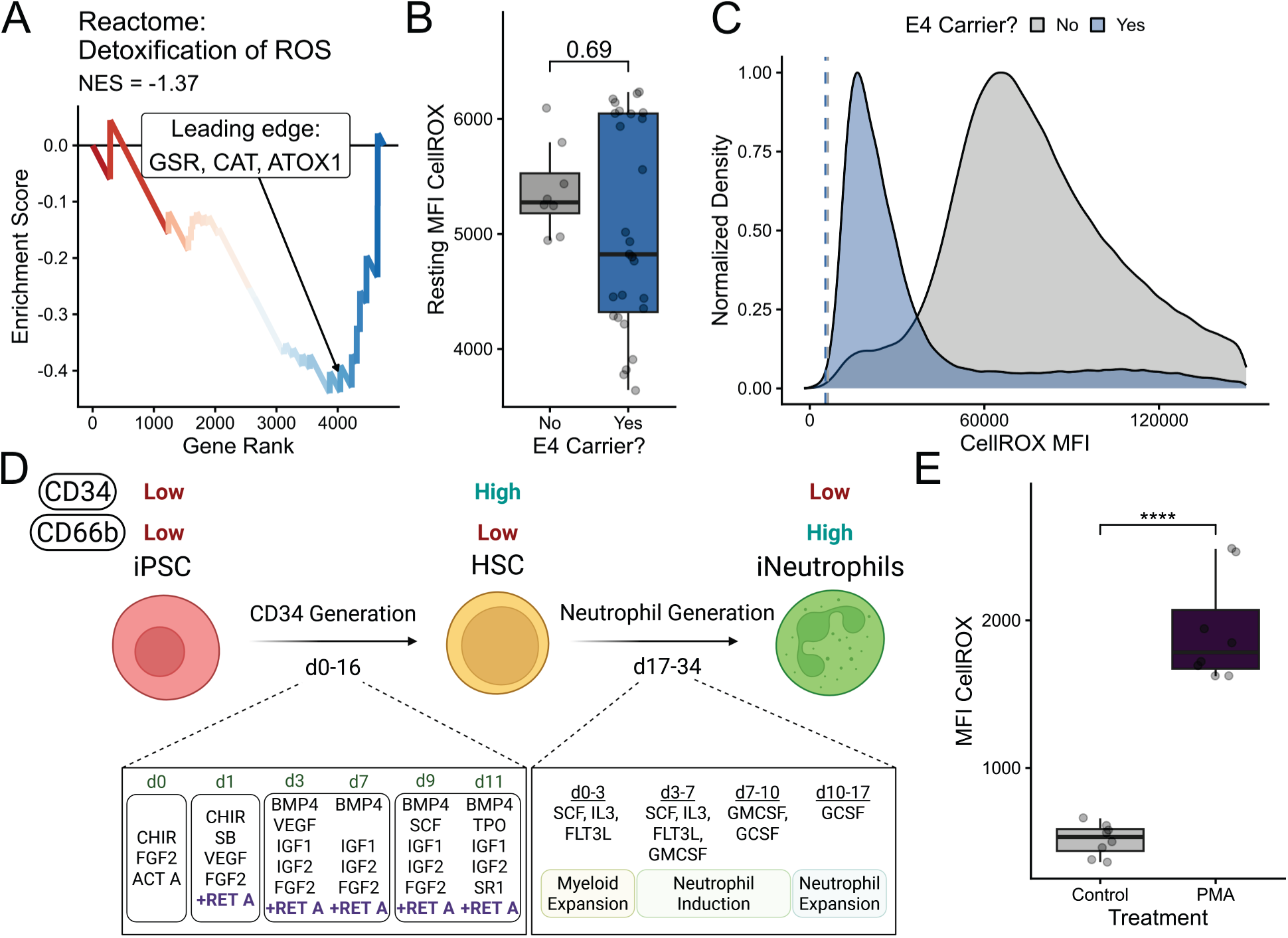
**A.** Pathway analysis results from RNA-seq of neutrophils isolated from human donors in a clinical cohort. Negative enrichment scores indicate reduced expression in carriers of *APOE4*. **B.** CellROX signal in human donor neutrophils in the absence of PMA induction. **C.** Representative normalized density plots of the CellROX signal in human donor neutrophils after induction with PMA. Dotted lines show the mean CellROX MFI of the same samples in the absence of PMA. **D.** Schematic of the protocol for generation of human iNeutrophils. **E.** CellROX staining of iNeutrophils with or without PMA treatment, verifying that iNeutrophils undergo oxidative burst in response to PMA.

## METHODS

### Antibodies

| **Target** | **Clone** | **Source** | **Catalog #** | **Fluorochrome** | **Dilution** |
|---|---|---|---|---|---|
| **Flow Cytometry** |  |  |  |  |  |
| CD10 | HI10a | BD Biosciences | 612826 | BUV737 | 1:100 |
| CD117 | ACK2 | BioLegend | 135135 | APC/Cy7 | 1:250 |
| CD11b | M1/70 | BioLegend | 101226 | APC/Cy7 | 1:500 |
| CD11b | ICRF44 | BD Biosciences | 562793 | FITC | 1:100 |
| CD11c | N418 | BioLegend | 117347 | PE-Dazzle594 | 1:500 |
| CD14 | M5E2 | BD Pharmingen | 561708 | APC | 1:100 |
| CD15 | W6D3 | BD Horizon | 568288 | BV786 | 1:500 |
| CD150 | TC15-12F12.2 | BioLegend | 115927 | BV605 | 1:250 |
| CD16 | 3G8 | BD Biosciences | 555407 | PE | 1:100 |
| CD34 | 581 | BD Pharmingen | 560710 | PE/Cy7 | 1:100 |
| CD38 | HIT2 | BioLegend | 303528 | BV711 | 1:100 |
| CD4 | RM4-5 | BioLegend | 100553 | BV510 | 1:500 |
| CD45 | 30-F11 | BioLegend | 103128 | AF700 | 1:500 |
| CD45 | HI30 | BD Biosciences | 560566 | BUV605 | 1:100 |
| CD45 | 30-F11 | BioLegend | 103121 | AF488 | 1:250 |
| CD48 | HM48-1 | BioLegend | 103411 | APC | 1:250 |
| CD62L | DREG-56 | BioLegend | 304814 | APC/Cy7 | 1:100 |
| CD66b | G10F5 | BD Biosciences | 562254 | PerCP/Cy5.5 | 1:100 |
| CD8a | 53-6.7 | Invitrogen | 45-0081-80 | PerCP/Cy5.5 | 1:500 |
| F4/80 | BM8 | BioLegend | 123116 | APC | 1:500 |
| Lin-1 | Mixed | BioLegend | 79923 | AF700 | 1:250 |
| Ly6G | 1A8 | BioLegend | 127608 | PE | 1:500 |
| MHC-I | M1/42 | BioLegend | 125505 | PE | 1:250 |
| NK1.1 | PK136 | BioLegend | 108706 | FITC | 1:500 |
| Sca-1 | D7 | BioLegend | 108139 | BV785 | 1:250 |
| TCRβ | H57-597 | BioLegend | 109243 | BV711 | 1:500 |
| citH3 | E4O3F | Cell Signaling Technology | 97272 | N/A | 1:500 |
| αRabbit | Poly4064 | BioLegend | 406403 | FITC | 1:500 |
| αRabbit | Poly4064 | BioLegend | 406414 | AF647 | 1:500 |
| Live/Dead | N/A | Invitrogen | 65-0866-14 | eFluor506 | 1:1,000 |
| Live/Dead | N/A | Roche | 10236276001 | DAPI | 0.05µg/mL |
| Mouse FcX PLUS | S17011E | BioLegend | 155604 | N/A | 1:100 |
| Human FcX | N/A | BioLegend | 422301 | N/A | 1:100 |
| **Western blotting** |  |  |  |  |  |
| Rabbit α-Gsr | Polyclonal | Invitrogen | PA5-70004 | N/A | 1:1,000 |
| Rabbit α-APOE | Monoclonal | Abcam | ab183597 | N/A | 1:1,000 |
| Mouse α-Hsc70 | B-6 | Santa Cruz | sc-7298 | N/A | 1:10,000 |
| Rabbit α-Vinculin | Polyclonal | Cell Signaling Technology | 4650T | N/A | 1:500 |
| Mouse α-Cyclin D | 1/Cyclin D3 | Abcam | ab289546 | N/A | 1:1,000 |
| Goat α-Mouse | Polyclonal | Invitrogen | 31430 | N/A | 1:10,000 |
| Goat α-Rabbit | Polyclonal | Invitrogen | 65-6120 | N/A | 1:20,000 |
| **CUT&RUN** |  |  |  |  |  |
| CTCF | Monoclonal | EpiCypher | 13-2014 | N/A | 1µL/reaction |
| H3K4me3 | 2909-3D7 | EpiCypher | 13-0060 | N/A | 1µL/reaction |
| IgG Control | Polyclonal | EpiCypher | 13-0042 | N/A | 1µL/reaction |

### Mice

Mice bearing knock-in of human *APOE2*, *APOE3*, or *APOE4* in the murine *Apoe* locus [B6.129P2-*Apoe^tm1(APOE*2)Mae^* N9 (*APOE2*), B6.129P2-*Apoe^tm2(APOE*3)Mae^* N8 (*APOE3*) and B6.129P2-*Apoe^tm3(APOE*4)Mae^* N8 (*APOE4*)] were purchased from Taconic Biosciences and maintained in our facilities. Mice were weaned at the third postnatal week, genotyped in-house and kept on a 12h/12h light/dark cycle (lights on at 7:00) with access to food and water ad libitum. Both female and male mice were used for experiments. Animal care and experimentation were according to NIH guidelines and were approved by the Institutional Animal Care and Use Committee at The Rockefeller University (protocols #20010 and #23007).

For penicillamine feeding experiments, mice were provided with penicillamine in their drinking water for 14d prior to inoculation and then continuing for the duration of the infection study. Penicillamine was provided in drinking water at 3g D-(-)-Penicillamine (Thermo Fisher Scientific) per 500mL, with 25g sucrose per 500mL added to both control and penicillamine water to improve palatability. Water was replaced at least once per week or as needed.

### Murine bone marrow and neutrophil isolation

Mice were humanely euthanized by cervical dislocation and their tibias and femurs were surgically removed. Bones were sterilized by rinsing twice in 70% EtOH and once in PBS before their ends were trimmed and the marrow was flushed out with a 25G syringe loaded with ice-cold RPMI containing 10% FBS and 2mM EDTA (hereafter referred to as base neutrophil media). Crude bone marrow suspensions were subjected to red blood cell lysis by resuspension in 10mL of 0.2% NaCl for 30s followed by neutralization with 10mL of 1.6% NaCl. The resulting bone marrow suspensions were used to isolate neutrophils either by density gradient centrifugation or by magnetic bead enrichment.

For density gradient centrifugation, cells were resuspended in 1mL of ice-cold PBS. A density gradient was generated by layering 3mL of room-temperature Histopaque-1077 on top of 3mL of room-temperature Histopaque-1119 in a 15mL conical. Cells were gently added to the top of this gradient and centrifuged at 2000rpm for 30min with acceleration 5 and no brake. Neutrophils were retrieved from between the two Histopaque layers and washed twice with base neutrophil media. For magnetic bead enrichment, cells were used as input for the protocol provided by the manufacturer (Miltenyi Biotec). Unless indicated otherwise, neutrophils were maintained in base neutrophil media.

### Flow cytometry for surface markers and cellular ROS

Cell suspensions were resuspended in 1:100 dilutions of TruStain FcX (BioLegend 101319 or 422301 for mouse or human, respectively) in Cell Staining Buffer (BioLegend) for 10min on ice to block low affinity Fc receptors. Conjugated antibody dilutions in Cell Staining Buffer were added directly to the Fc-blocked cell suspensions and cells were incubated for 15min at RT. Cells were then washed twice with Cell Staining Buffer before being resuspended in Cell Staining Buffer containing 0.05µg/µL DAPI. Cells were analyzed on an Attune NxT flow cytometer (Thermo Fisher Scientific).

If performing flow cytometry for cellular ROS, crude bone marrow suspensions were incubated at 37°C in base neutrophil media with 5μM CellROX Deep Red and with or without 1.6μM PMA for 20min before being washed once with Cell Staining Buffer and proceeding with low affinity Fc receptor blocking. For NAC pretreatment, bone marrow suspensions were incubated in base neutrophil media containing 1mM NAC (made fresh) for 60min prior to PMA/CellROX induction.

### Single-cell sequencing

Crude bone marrow suspensions were generated from the tibias and femurs of mice using the same method as described above. Murine bone marrow cells were collected from *E2*, *E3* and *E4* mice as described above and flow sorted based on expression of lineage-determining markers (BioLegend; CD3e, Ly6G, Ly6C, CD11b, CD45R, and TER-119; hereafter referred to as Lin) as well as Sca1 and CD117. DAPI-negative cells were collected from the Lin^+^ (fully differentiated), Lin^-^Sca1^+^CD117^+^ cells (intermediate differentiation), and Lin^-^Sca1^-^CD117^-^ (hematopoietic stem cells) gates and mixed at equal number to ensure good representation of all stages of differentiation. At the same time, spleens from these mice were surgically removed, passed through a 70µm mesh, and washed twice in Cell Staining Buffer before flow sorting to isolate DAPI-negative CD45^+^ splenocytes from each sample.

Each of the resulting six samples (*E2*, *E3*, and *E4* bone marrow and spleen samples) were subsequently stained with 0.5μg of TotalSeq-C mouse hashing antibody (BioLegend), strained through a 40μm strainer (Flowmi), and resuspended in PBS containing 0.04% BSA at ∼1500 cells/μL for superloading as previously described. Libraries were prepared using 10X Genomics 5’v2 chemistry with VDJ and Feature Barcoding per manufacturer’s instructions and sequenced on an Illumina NovaSeq SP. Three mice were pooled together per genotype for each library.

Counts matrices were produced using Cell Ranger version 6.1.1 with alignment against mm10 as a reference genome. Hashed demultiplexing was performed using Cell Ranger multi, with read R2 and pattern 5PNNNNNNNNNN(BC). Hashing sequences used for each sample are provided in the table below:

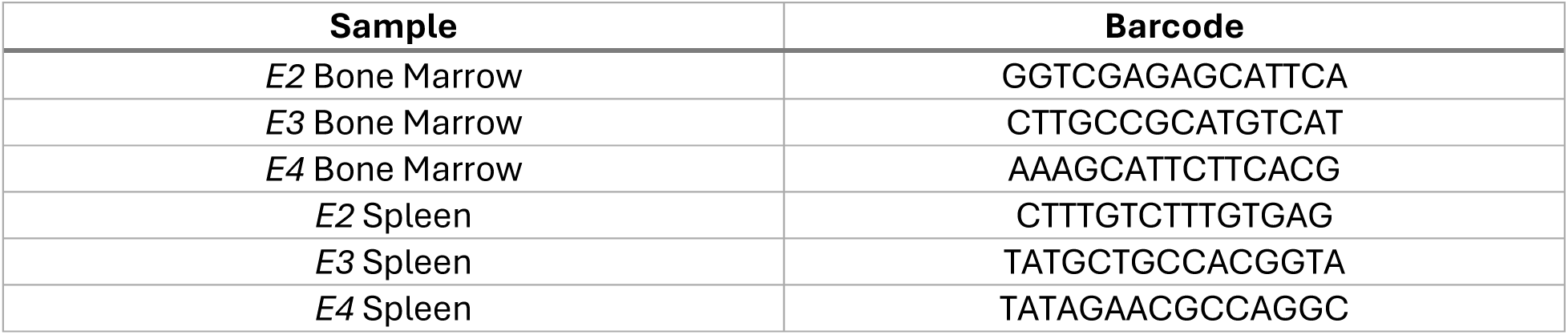

Demultiplexed counts matrices were loaded into Seurat^88^, filtered by QC metrics such as mitochondrial read percent, number of RNA molecules, and number of genes using the MiQC pipeline, and subjected to SCT normalization, regressing for mitochondrial fraction, library of origin, and cell cycle. VDJ libraries were processed using the djvdj^89^ package. The normalized dataset was clustered and manually annotated to generate the final single-cell structure for downstream analysis.

### Live-cell imaging

Neutrophils were isolated by density gradient centrifugation as described above. Cells were resuspended in base neutrophil media to which we added 5μM CellROX Deep Red for ROS imaging or 200nM Cytotox Green (Sartorius) for viability imaging. 30k cells in 150μL of medium were added to each well of a flat-bottom 96-well plate, using only the interior 60 wells. The outer border wells of the plate were each filled with 200μL of water to reduce evaporative loss in wells containing cells. The plate was incubated for 30min at 37°C to equilibrate. In the meantime, solutions containing treatments (1.6μM PMA, 1mM BSO, 200μM or 2mM tBHP, 1mM GSHMEE, 1mM CuCl_2_, 4mM D-penicillamine, or 50μg/mL pHrodo *E. coli* bioparticles (Sartorius)) were prepared in base neutrophil media and allowed to equilibrate to 37°C in the incubator. After equilibration, 50μL of medium with or without treatments was added to each well. Plates were loaded into an Incucyte S3 live-cell analyzer set to capture 4 images per well at 30min intervals, imaging with both red and green channels active at 20× magnification in non-adherent cell-by-cell mode.

### Intracellular flow cytometry for citrullinated histone H3

Crude bone marrow suspensions were produced as described above. Cells were counted and plated at 1×10^6^ cells per well in 50μL in a U-bottom 96-well plate. 50μL of 1.6μM PMA diluted in RPMI was added to each well and the plate was incubated for 60min at 37°C. Cells were washed with RPMI once, centrifuging at 4°C and 400g for 5min, then resuspended in 50μL of Cell Staining Buffer containing 1:100 dilutions of TruStain FcX and incubated for 10min on ice. 50μL of Cell Staining Buffer containing an antibody cocktail with 1:250 CD45-AF488, 1:250 CD11b-APC/Cy7 and 1:250 Ly6G-PE was added to each well, and cells were incubated for 20min on ice, protected from light. Stains were diluted out via addition of 100μL Cell Staining Buffer, then samples were centrifuged and resuspended in 40μL of fixation buffer (Abcam) and incubated for 15min at room temperature, protected from light. Cells were washed by addition of 150μL PBS, centrifugation, and addition (without disturbing the pellet) of 25μL permeabilization buffer (Abcam) containing a 1:500 dilution of rabbit anti-citH3 primary antibody. Cells were incubated for 15min at room temperature, protected from light, and then washed by addition of 150μL PBS, centrifugation, and addition (without disturbing the pellet) of 25μL permeabilization buffer (Abcam) containing a 1:500 dilution of anti-rabbit AF647 secondary antibody. Cells were incubated for 15min at room temperature, protected from light, and then resuspended in 200μL of Cell Staining Buffer. Samples were run on an Attune NxT flow cytometer.

### Seahorse XF measurement of oxygen consumption and extracellular acidification

Neutrophils were isolated by density gradient centrifugation as described above. A Seahorse XF96 plate was prepared by addition of 25μL of precoat solution (91.6μL Cell-Tak (Corning) + 2.61mL 0.1M sodium bicarbonate + 45.8μL 1N NaOH, mixed fresh) to each well followed by incubation for 20min at room temperature and then three washes with 200μL water. Cells were plated in this precoated plate at 50k/well in 160μL complete XF media (XF RPMI (Agilent) + 2mM L-glutamine, 1mM pyruvate, and 10mM glucose). 30μL of 3μM Rot/AA was loaded in port A and 30μL of 1μM PMA was loaded in port B of the XF96 plate. Samples were loaded into a Seahorse XF Analyzer (Agilent), with port A injection at 5min and port B injection at 30min. Oxygen consumption rate and extracellular acidification rate were tracked over 4 hours, measuring every 6min.

### Neutrophil TMT proteomics

Neutrophils were isolated by magnetic bead enrichment (Miltenyi Biotec), washed twice in PBS, spun down at 4°C at 400g for 5min, and stored at -80°C for future processing. Frozen cell pellets were lysed in 120µL SDS lysis buffer (1× PBS pH 7.0, 1% SDS) for at least 5min at room temperature, then placed on ice. Lysates were homogenized by sequential passage through 18- and 26-gauge needles and briefly sonicated on ice (50% amplitude; 5s on/off cycles, 30s total) to reduce viscosity from nucleic acids. Protein concentration was determined using a Pierce Micro BCA assay. At this stage, lysates were stored at -80°C and subsequently used for bulk proteomics or proteomic redox profiling experiments.

We adapted a Streamlined Tandem Mass Tag Protocol^90^ for bulk proteomics experiments. Unless otherwise noted, all steps below were performed at room temperature. For each sample, 40–60µg protein was adjusted to 100µL in lysis buffer. Proteins were reduced with 5mM TCEP for 15min, alkylated with 10mM iodoacetamide (IAA) for 30min in the dark, and quenched with 10mM DTT for 15min. Proteins were precipitated by methanol–chloroform extraction (400µL methanol, 100µL chloroform, 300µL water) followed by washing the disk carefully with 400µL methanol and air-drying. Protein disks were resuspended in 100µL 200mM EPPS pH 8.5 containing 2µg Lys-C and 1µg trypsin and digested overnight at 37°C with shaking. The resultant peptides were stored at -80°C.

To label peptides, 80μL peptide aliquots from each sample were mixed with 30µL acetonitrile and 8µL TMTpro reagent and incubated for 1h. Reactions were quenched with 2µL 50% hydroxylamine for 15min. A 4µL aliquot from each sample was pooled, desalted using StageTips as previously described^90^, and analyzed by high-resolution MS2 for label-check normalization. During this stage, the remaining sample was stored at -20°C. Based on the label check, samples were then pooled 1:1, dried by SpeedVac, desalted using Sep-Pak cartridges, and resuspended in Buffer A (10mM ammonium bicarbonate pH 8.0, 5% ACN). Peptides were separated via HPLC with a 50min linear gradient from 13% to 42% Buffer B (10mM ammonium bicarbonate pH 8.0, 90% ACN) with a flow rate of 0.6mL/min. The resultant fractions in a 96-well plate were sub-pooled into superfractions in an alternating pattern to maximize separability. Superfractions were dried, resuspended in 1% formic acid, acidified drop-wise with 1% TFA, then desalted via StageTips. The final samples were dried, resuspended in 5% formic acid/5% ACN, then analyzed by high-resolution MS2.

All data acquisition was performed on an Orbitrap Exploris 480 (Thermo Fisher Scientific) or Orbitrap Ascend (Thermo Fisher Scientific).

The Exploris was coupled to a Proxeon NanoLC-1200 UHPLC attached to a 100 µm capillary column packed with 35cm of Accucore 150 resin (2.6μm, 150Å; ThermoFisher Scientific) at a flow rate of ∼450nL/min over a 120min gradient. The scan sequence began with an MS1 spectrum (Orbitrap analysis, resolution 60,000, 350-1350Th, automatic gain control (AGC) was set to “standard” and the maximum injection time was set to “auto”). A 1sec TopSpeed cycle was used for each of three compensation voltages (-30, -50, -70V). The hrMS2 stage consisted of fragmentation by higher energy collisional dissociation (HCD, normalized collision energy 36%) and analysis using the Orbitrap (AGC 100,000, maximum injection time was set at 120ms, isolation window 0.6Th, resolution 45,000 with turbo TMT activated). Dynamic exclusion was set to 120s.

The Ascend was used in hrMS2-mode. The mass spectrometer was coupled with a Neo Vanquish liquid chromatograph. Peptides were separated on a 100μm inner diameter microcapillary column packed with ∼35cm of Accucore C18 resin (2.6μm, 150Å, Thermo Fisher Scientific) at a flow rate of ∼450nL/min across a 135min gradient. A 1sec TopSpeed cycle was used for each of three compensation voltages (-30, -50, -70V). The scan sequence began with an MS1 spectrum (Orbitrap analysis, resolution 60,000, 350-1350Th, automatic gain control (AGC) target 100%, maximum injection time “auto”). The hrMS2 stage consisted of fragmentation by higher energy collisional dissociation (HCD, normalized collision energy 36%) and analysis using the Orbitrap (AGC 200%, maximum injection time 120ms, isolation window 0.6Th, resolution 45,000). Dynamic exclusion was set to 120s. The sample was injected a second time with a second set of compensation voltages (-40, -60, -80V).

Spectra were searched against UniProt mouse proteins concatenated with contaminant and reversed decoy sequences, using a Comet-based in-house pipeline, as previously described^90^. Briefly, C-carbamidomethylation and TMTpro labeling of peptide N-termini and K were set as static modifications and M oxidation was used as a variable modification. PSMs were filtered to 1% FDR using a linear discriminant analysis-based approach. Following assembly, protein groups were likewise filtered to 1% FDR. Peptides were normalized such that the sum TMT signal-to-noise (SN) in each channel was equalized across channels.

### Murine complete blood counts

Blood was drawn from mice retro-orbitally by introduction of a heparin-coated capillary tube into the medial canthus of the eye of anesthetized mice and collected into EDTA-coated tubes. A maximum of 200μL of blood was drawn from a mouse at a time. Automated analysis was performed on a Sysmex XN-1000V hematology analyzer and the following parameters were determined: white blood cell count, red blood cell count, hemoglobin concentration, hematocrit, mean corpuscular volume, mean corpuscular hemoglobin, mean corpuscular hemoglobin concentration, red blood cell distribution width standard deviation and coefficient of variation, reticulocyte relative and absolute counts, reticulocyte maturation stage, immature reticulocyte fraction, hemoglobin content of reticulocytes, platelet count, platelet distribution width, mean platelet volume, and relative and absolute counts of neutrophils, lymphocytes, monocytes, eosinophils, and basophils. Samples were analyzed using the analyzer’s validated pre-dilution mode, which has been found to normalize misclassification of eosinophils caused by gating issues. A total of 70μL 1:7 diluted blood was used for each sample.

### Metabolomics and lipidomics

For biphasic separation of polar metabolites and lipids, neutrophils were isolated from mice by density gradient centrifugation, washed twice with sterile-filtered 0.9% NaCl in MS-grade water, and resuspended in 300μL MS-grade methanol containing 1μM heavy amino acid mass spec standard (Cambridge Isotope Laboratories) before being topped off with 150μL of MS-grade water and vortexed well. 200μL MS-grade chloroform containing 25μL/mL heavy lipid mass spec standard (Avanti) was added to each tube. Samples were vortexed thoroughly for 10min at 4°C and centrifuged at 21,000g for 10min at 4°C to separate phases. The top methanol layer and bottom chloroform layer were carefully separated into new Lo-Bind tubes and evaporated under nitrogen. Metabolite samples were resuspended in 60μL of 50% acetonitrile in water before injection into a HILIC column, data were searched against a polar metabolite library, and peaks were manually integrated using Skyline Daily v23.0.9.187. Lipid samples were resuspended in 60μL of 65:35:5 isopropanol:acetonitrile:water before injection into a C18 column, searched using LipidSearch 4.2.27, and manually integrated using Skyline Daily v23.0.9.239. Retention times were matched against in-house standards. Metabolomics data were analyzed in part using MetaboAnalyst^91^ to associate metabolites with annotated pathways.

### Retroviral preparation

Retroviruses were generated via lipofection of 10cm dishes of 293LTV cells. Cells were lipofected at ∼40% confluency. Lipofectamine 3000 (Thermo Fisher Scientific) was used according to manufacturer instructions, using 3μg of each plasmid (i.e. 3HA-ERHBD-Hoxb8, Retro_Env_Ecotropic, and Retro_GagPol). 6h after addition of lipofection mix, plates were topped off with 6mL of DMEM containing 10% FBS. Media was fully changed out for DMEM containing 10% FBS the next day, and viral supernatant was harvested 48h and 72h after lipofection. Viral supernatants were clarified by centrifugation at 4,300g at 4°C for 10min before being stored at -80°C.

### Generation of conditionally immortalized granulocyte-monocyte progenitors

Immortalized GMPs were prepared as previously described^55^. Unless otherwise indicated, all recombinant cytokines were procured from PeproTech. Crude bone marrow suspensions were prepared as described above and then used as input for bone marrow progenitor isolation using magnetic bead enrichment (Miltenyi Biotec). Enriched cells were cultured for 3d in stem cell medium (RPMI + 10% FBS + 1% pen-strep-glutamine + 10ng/mL IL-3, 20ng/mL IL-6, 25ng/mL SCF). After 3d expansion, a 12-well tissue culture plate was precoated with 1mL of 10μg/mL fibronectin in PBS overnight at 37°C. Expanded cells were collected, resuspended at 1×10^5^-1×10^6^/mL in progenitor outgrowth medium (OptiMEM + 10% FBS + 1% pen-strep-glutamine + 10ng/mL SCF + 30μM β-mercaptoethanol + 1μM β-estradiol) with 10μg/mL polybrene. 250μL of cells were added to each well along with 1.5mL of retroviral supernatant containing 3HA-ERHBD-HoxB8 (Addgene) or a mock supernatant. Cells were spinfected at room temperature for 90min at 1500g, then topped off with 3mL of progenitor outgrowth medium and incubated overnight. The next day, spinfected cells were transferred to GMP medium (RPMI with 10% FBS, 1% pen-strep-glutamine, 1μM β-estradiol, and 100ng/mL SCF). Cells were passaged for 3 weeks until mock-infected cells were fully dead. Single-cell clones were then selected by limiting dilution at 0.3 cells/well.

Conditionally immortalized GMPs were differentiated to macrophages and neutrophils by retraction of β-estradiol from their culture medium. After 4-6d, differentiation was determined by flow cytometry against both F4/80 and Ly6G. GMPs robustly differentiated into both neutrophils and macrophages, though independent lines displayed inter-clone variability in their bias for each lineage. Cell identities were validated by flow sorting F4/80+ and Ly6G+ populations, isolating RNA via the Direct-zol RNA kit (Zymo) per manufacturer’s instructions, and using this RNA as input for RNA-seq (Azenta). RNA-seq libraries were processed by pseudoalignment with Salmon^92^ against mm10 followed by import and normalization with tximport^93^ and limma-voom^94^. Pathway analysis was performed using the fGSEA^95^ package.

### Bulk RNA-seq preparation and analysis

Neutrophils were isolated by density gradient centrifugation as described above. RNA was isolated from these cells using the Zymo Direct-zol RNA kit per manufacturer’s instructions and used as input for RNA-seq (Azenta). RNA-seq libraries were processed by pseudoalignment with Salmon against mm10 followed by import and normalization with tximport and limma-voom. Pathway analysis was performed using the fGSEA package.

### Redox-sensitive metabolomics

Redox-sensitive metabolomics was performed as previously described^96^. For primary murine neutrophil experiments, neutrophils were isolated from mice by density gradient centrifugation. For conditionally immortalized GMP experiments, GMPs were counted and seeded at 2×10^6^ cells per well in a U-bottom 96 well plate in GMP medium. For experiments in which GMPs were pretreated prior to metabolomics, cells were incubated for 120min in GMP medium with or without 50μM CuCl_2_ or 400μM penicillamine. Cells were washed twice with sterile-filtered 0.9% NaCl in MS-grade water and resuspended in 240μL of MS-grade methanol. 60μL of derivatization solution (25mM ammonium acetate, 2.5mM sodium ascorbate, 10μM labeled glutathione, and 1μM heavy amino acid mix made in MS-grade water, with 20mM Ellman’s reagent freshly added) was immediately added to each tube. Samples were vortexed well for 15s, sonicated for 10min (30s on, 30s off) at 4°C, and centrifuged at 21,000g for 10min at 4°C. Supernatant was transferred to a new Lo-Bind tube and evaporated under nitrogen. Samples were resuspended in 25μL of a 2:2:1 acetonitrile:methanol:water mixture. After vortexing, they were centrifuged at 21,000g for 15min. Then, 20μL of the supernatant was transferred to an HPLC vial, and the remaining volume was pooled to prepare a QC sample for monitoring instrument variability such as mass error, chromatographic shift, and internal standard signal.

Samples were analyzed using LC-MS on a QE+ Orbitrap mass spectrometer coupled with a Vanquish UPLC System (Thermo Fisher Scientific). For chromatographic separation, samples were loaded on a SeQuant ZIC-pHILIC column (150×2.1mm, 5-μm polymeric) and a SeQuant ZIC-pHILIC Guard Kit (20×2.1mm) at 40°C and eluted with a solvent system composed of mobile phase A (20mM ammonium carbonate and 0.1% ammonium hydroxide in water at pH 9.3) and mobile phase B (100% acetonitrile). The injection volume was set to 5μL, and samples were maintained at 4°C. The gradient (vol/vol) used was as follows: 0-22min, linear gradient from 90% to 40% B; 22-24min, held at 40% B; 24-24.1min, returned to 90% B; 24.1-30min, equilibrated at 90% B at a flow rate of 150μL/min. Mass spectrometry was operated in polarity-switching mode for MS1 acquisition with the following source conditions: spray voltage, +3.5kV and -2.5kV; sheath gas, 40AU; auxiliary gas, 15AU; ion-transfer tube temperature, 350°C; probe heater temperature, 250°C. Samples were analyzed with the following acquisition parameters. MS1 scans: resolution, 70,000; AGC target, 1×10^6^; maximum injection time, 80ms; m/z ranges, 55-202Th and 200-1000Th. The instrument was externally calibrated weekly using Pierce Calibration Solution (Thermo Fisher Scientific). Data were analyzed using Skyline Daily v25.1.1.147.

### Colorimetric Gsr activity assay

Neutrophils were isolated by density gradient centrifugation as described above, washed twice in PBS, counted, and resuspended in 100μL of RIPA buffer per 1×10^6^ cells. Lysates were incubated on ice for 10min, vortexing regularly, then centrifuged at 21,000g for 10min at 4°C. Supernatants were transferred to a fresh tube and used as input for a GSR activity assay per manufacturer recommendations (Arbor Assays), diluting lysates at 1:10 in RIPA buffer before use.

### GSH/GSSG content measurement

Neutrophils were isolated by density gradient centrifugation as described above, washed twice in PBS, counted, and resuspended at 2×10^6^ cells/mL in HBSS. 20μL of cells was added to each well of a white-walled, clear-bottom 96 well assay plate. The plate was then subjected to the GSH/GSSG-Glo assay per manufacturer recommendations (Promega).

### Cysteine profiling mass spectrometry

We adapted a previous protocol originally designed for activity-based protein profiling of cysteines^97^. By omitting a competitor electrophile, our approach essentially quantifies free cysteines in the sample that are accessible to a desthiobiotin-iodoacetamide (DBIA) chemical probe. For each sample, 20µg protein was diluted to 1µg/µL in SDS lysis buffer. Free thiols were labeled with 10µL 2mM DBIA for 1.5h in the dark. 4μL pre-washed SP3 beads were added, and samples were reduced with 36µL 20mM DTT in ethanol for 10min with gentle shaking. Bead-bound proteins were washed twice with 150µL 80% ethanol, then alkylated with 25µL 20mM IAA in HEPES for 30min in the dark, labeling the remaining cysteines that were not blocked by DBIA. Excess IAA was quenched with 50µL ethanol containing 20mM DTT for 10min. Beads were washed thrice with 80% ethanol, then resuspended in 30µL 200mM EPPS pH 8.5 containing 0.2µg Lys-C and 0.2µg trypsin and digested overnight at 37°C with shaking.

Digested peptides (∼30µL) were labeled with 11µL ACN and 4µL TMTpro reagent for 1h with shaking, then quenched with 7µL 5% hydroxylamine for 15min. Samples were pooled, and residual peptides were recovered by washing the original tubes with 30µL 50% ACN. The combined samples were dried, resuspended in 500µL 10% formic acid, desalted using Sep-Pak cartridges, and dried overnight to ensure thorough removal of formic acid. Peptides were resuspended in 300µL 100mM HEPES pH 7.4 and incubated with 50µL Pierce High Capacity Streptavidin Agarose resin (Thermo Fisher Scientific) for at least 2h with end-over-end rotation. Beads were transferred to Ultrafree-MC centrifugal filter (0.22μm pore size PTFE; Millipore Sigma) tubes and washed sequentially with 2×300 µL HEPES + 0.05% NP-40, then 3×300 µL HEPES, then 1×400 µL water. The flowthrough was reserved and desalted as above to obtain channel-wise normalization factors. Peptides were eluted with 80% ACN/0.2% formic acid sequentially (20min, 10min, and immediate spins), followed by two additional elutions, including a 72°C incubation (10min). All eluates were combined and dried via SpeedVac. Peptides were resuspended in 1% formic acid, desalted via StageTips, dried again, and resuspended in 5% formic acid/5% ACN for MS2 analysis.

Data acquisition and analysis was performed as described above for neutrophil TMT proteomics, with three modifications. First, C-DBIA labeling (+239.1628 Da) was included as an additional modification. Second, DBIA-tagged peptides were filtered using the AScorePro approach^98^ with a cutoff of 13. Third, peptides were normalized such that the flowthrough sum TMT SN in each channel was equalized across channels.

### Quantitative western blots

Neutrophils were isolated by density gradient centrifugation as described above. For Gsr quantitative blots, macrophages were isolated by carefully collecting the uppermost layer of cells in the Histopaque gradient. Cells were washed twice in PBS, then lysed in 30μL of RIPA, incubating on ice 10min with frequent vortexing before centrifuging at 21,000g for 10min and collecting the supernatant. To form quantitative ladders, recombinant APOE3 (PeproTech) or human GSR (R&D Systems) were diluted to the appropriate concentrations such that 26μL would represent the indicated amount of protein. 26μL of cell lysates and standards were combined with 10μL of 6× LDS sample buffer and 4μL of NuPAGE reducing agent, then boiled at 95°C for 5min. Samples were loaded on NuPAGE 4-12% Bis-Tris gels and run at 130V for 90min, then transferred to nitrocellulose by wet transfer and blocked for 1h in TBS-Tween containing 5% BSA. Blots were incubated overnight at 4°C in TBS-Tween containing 5% BSA and a 1:400 dilution of APOE antibody (Atlas Antibodies) or 1:1000 dilution of GSR antibody (Invitrogen). After secondary antibody incubation, blots were visualized by chemiluminescence and imaged on a ChemiDoc Touch imaging system (Bio-Rad).

### AMS western blot

Neutrophils were isolated by density gradient centrifugation as described above and the AMS blot was performed as previously described^99^. 3×10^6^ cells were counted and centrifuged at 4°C at 400g for 3min. Cells were resuspended in PBS, 10mM dithiothreitol in PBS, or 10mM diamide in PBS before being incubated for 5min at 37°C. Cells were pelleted again and resuspended in 25mM N-ethylmaleimide in PBS before being incubated for 10min at room temperature to allow conjugation to reduced thiols. Cells were washed twice in PBS, then lysed in 200μL of RIPA buffer (G-Biosciences) with 1× Halt protease inhibitor (Thermo Fisher Scientific). Lysates were incubated on ice for 10min, vortexing frequently, then spun down at 21,000g for 10min at 4°C. 170μL of the resulting supernatant was transferred to a fresh tube containing 18μL of 10% v/v SDS. Samples were boiled at 98°C for 5min, then cooled completely on ice. Oxidized thiols were then exposed by addition of TCEP (neutralized to pH 7.2 with NaOH) to a final concentration of 10mM, followed by 10min incubation at room temperature. These newly exposed thiols were quenched by addition of 20μL 4-acetamido-4′-maleimidylstilbene-2,2′-disulfonic acid to 80μL of TCEP-reduced sample. Samples were rotated end-over-end for 60min at room temperature, then diluted with 30μL of 6× non-reducing SDS sample buffer. Samples were then run on an 8% Tris-glycine gel for 180min at 100V, transferred to nitrocellulose by wet transfer, blocked in 5% BSA in TBS-Tween, and blotting for Gsr with a 1:1000 dilution of antibody in 5% BSA in TBS-Tween at 4°C overnight. Blots were washed 3× with TBS-T, subjected to secondary antibody incubation, visualized by chemiluminescence, and imaged on a ChemiDoc Touch imaging system (Bio-Rad).

### Cycloheximide pulse-chase

Neutrophils were isolated by density gradient centrifugation as described above from three C57BL/6 mice and pooled. 2.5×10^6^ cells were incubated in base neutrophil media with or without 200μM tBHP for 8h. At 0h, 4h, 6h, and 7h into incubation, cycloheximide was added to the culture media to produce a final concentration of 50μg/mL, thereby generating a time course of 0/1/2/4/8h cycloheximide treatment. Cells were then spun down at 4°C and 400g for 5min, washed twice with PBS, and lysed with 100μL RIPA lysis buffer. Protein yield was quantified by BCA assay and 5μg of protein was loaded onto each lane of a NuPAGE 4-12% Bis-Tris gel. Gels were run, transferred, blocked, and stained as described above for Gsr, vinculin (as a stable control), and cyclin D (as an unstable control).

### qPCR

Neutrophils were isolated by density gradient centrifugation as described above. RNA was isolated from neutrophils via the Direct-zol RNA kit (Zymo) per manufacturer’s instructions and used as input for one-step qPCR reactions using the Luna Universal system (New England Biolabs). Primer sequences are in the table below. Samples were cycled as follows: 55°C 10min, then 95°C for 60s, then 40 cycles of 95°C 10s → 60°C 60s.

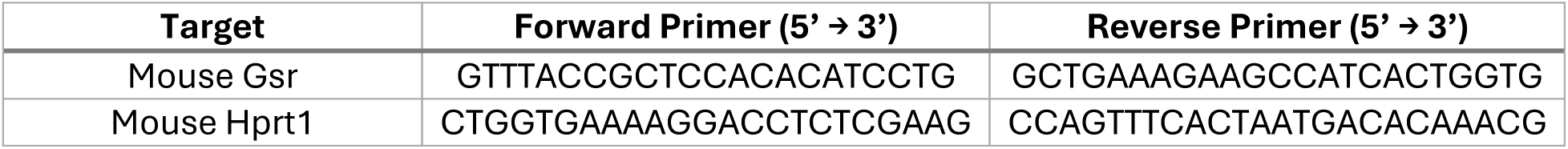

### ATAC-seq

Neutrophils were isolated by density gradient centrifugation as described above. 1.5×10^5^ neutrophils were added to each well of a U-bottom 96 well plate and used as input for ATAC-seq library prep using preassembled pre-indexed transposomes per manufacturer recommendations (Active Motif). Tagmented DNA was isolated using a DNA cleanup kit (Macherey-Nagel) and was amplified for 9 cycles. Libraries were pooled at equimolar concentrations and sequenced on an Illumina NovaSeq X.

The resulting fastqs were preprocessed with NGmerge^100^, aligned with bowtie2^101^ to mm10, sorted and indexed with samtools^102^, and peak-called with Genrich^103^ using the ENCODE mm10 blacklist^104^. BigWig files were produced with binsize 10bp, normalizing to effective genome size 2,620,345,972 via RPGC and ignoring sex chromosomes. featureCounts^105^ was used to generate a counts matrix of reads in each called peak. These peak counts matrices were used as input for annotation with ChIPseeker^106^ and differential accessibility analysis with DESeq2^107^. Enriched motifs associated with differentially accessible regions were called with HOMER^108^. plotgardener^109^ was used to produce signal track plots.

### CUT&RUN

Neutrophils were isolated by density gradient centrifugation as described above. 7.5×10^5^ neutrophils were used as input for each CUT&RUN reaction, following the recommendations of the manufacturer (EpiCypher). Neutrophils were permeabilized with 0.001% digitonin as determined by treatment with digitonin concentrations from 0-0.1% and evaluation of cell permeability with trypan blue staining. Each sample was subjected to CUT&RUN against three antibodies: rabbit IgG as a negative control (EpiCypher, 1μL/reaction), H3K4me3 (EpiCypher, 1μL/reaction), and CTCF (EpiCypher, 1μL/reaction). The CUTANA *E. coli* Spike-in DNA Panel (EpiCypher) and SNAP-CUTANA K-MetStat Panel (EpiCypher) were added to each reaction per manufacturer recommendations and used downstream for normalization. Final libraries were indexed, pooled at equimolar concentration, and sequenced on an Illumina NovaSeq X.

The resulting fastqs were preprocessed with fastp^110^, aligned with bowtie2 to mm10 as well as to K12-MG1655 for bacterial reads, sorted and indexed with samtools, and peak-called with F-Seq2^111^ using the ENCODE mm10 blacklist. BigWig files were produced with binsize 10bp, normalizing to effective genome size 2,620,345,972 via RPGC and ignoring sex chromosomes, and scaling with normalization factor calculated from number of *E. coli* reads. featureCounts was used to generate a counts matrix of reads in each called peak. These peak counts matrices were used as input for annotation with ChIPseeker and differential occupuancy analysis with limma-voom. plotgardener was used to produce signal track plots.

### Micro-C

Neutrophils were isolated by density gradient centrifugation as described above, aliquoted at 1.2×10^6^ cells each in 1.5mL Eppendorf tubes, and stored at -80°C. Frozen cell pellets were subjected to Micro-C library preparation using the Dovetail Micro-C kit per manufacturer recommendations, with three modifications. First, four independent sublibraries were prepared from each mouse and pooled together for proximity ligation. Second, frozen pellets were solubilized in PBS containing disuccinimidyl glutarate immediately rather than after allowing pellets to thaw. Third, libraries were cleaned up with SPRI beads after crosslink reversal but before ligation capture to remove a concatemeric peak at ∼1,500bp that was present in all libraries and that we speculate may be an artifact of NETotic DNA linkages. Final libraries were indexed, pooled at equimolar concentration, and sequenced on an Illumina NovaSeq X at ≥3 billion read pairs per sample.

The resulting fastqs were preprocessed with fastp, aligned with bwa-mem to mm10, and processed to generate pairs files with pairtools^112^. Final bams were produced by sorting and indexing with samtools. Contact matrices were produced with JuicerTools Pre^113^. Compartments and TADs were called by Arrowhead^113^, FAN-C^114^, and Chromosight^115^, and consensus calls across all three were kept for downstream visualization. multiHiCcompare^116^ with cyclic joint loess normalization was used to identify regions with concordantly differential looping between groups. plotgardener was used to produce Micro-C visualization plots.

### RNA stability

Neutrophils were isolated by density gradient centrifugation as described above. Cells were incubated in base neutrophil media for 4 hours. Actinomycin D at a final concentration of 10μg/mL was added to cells 0, 2, or 3 hours into incubation to form 4h, 2h, 1h, and 0hr timepoints. Cells were then centrifuged at 4°C and 400g for 5min and used as input for total RNA isolation using the Direct-zol RNA kit (Zymo) per manufacturer’s instructions. This RNA was provided as input for RNA-seq (Azenta). RNA-seq libraries were processed by pseudoalignment with Salmon against mm10 followed by import and normalization with tximport and limma-voom.

Following sample normalization and quality filtering, RNA degradation dynamics were modeled for each gene by fitting logistic decay curves with the minpack.lm^117^ package for each genotype. To improve fidelity and success in fitting logistic decay curves, fits were attempted with initial parameter estimates predicted from empirical counts as well as with those same initial parameters perturbed by random noise. To quantify genotype-specific differences in transcript stability, the AUC for each transcript was calculated for each fitted logistic model and used to derive differential stability scores. Pathway enrichment analysis was subsequently performed using fGSEA to identify functional categories associated with altered RNA stability. Stability profiles were further integrated with differential expression data generated from bulk RNA-seq as described above to evaluate the relationship between transcript turnover and steady-state mRNA abundance.

### ICP-MS

Prior to ICP-MS, cells were washed 3× in 1mL of PBS without Ca^2+^ or Mg^2+^. Cells were then pelleted in acid-leached 1.7mL polypropylene microcentrifuge vials and stored frozen until shipment under dry ice to the analytical lab for metal determination. For digestion of the cells, 0.1mL of concentrated HNO_3_ was added to each vial, vortexed and let sit for 48 hours at room temperature. These acid digests were transferred using a pipettor into polystyrene autosampler tubes; vials were rinsed three times with 0.75 mL of 2.4% HNO_3_ and the rinses were added to the corresponding autosampler tube. Finally, 2.4% of HNO_3_ was added to each autosampler tube to reach a total volume of 5.0mL, and the solutions were mixed. These solutions were analyzed for trace elements by inductively coupled plasma mass spectrometry at the ICP-MS labs, Dept. of Geology and Geophysics, University of Utah. Elemental quantification was performed with a triple quadrupole ICPMS (Agilent 8900). An external calibration curve was prepared from 1g/L single element standards (Inorganic Ventures). Elements determined were Li, Na, Mg, K, Ca, Mn, Fe, Co, Ni, Cu, Zn, Rb, Sr, and Mo. Samples, calibration solutions, and blanks were spiked with 10ng/mL indium as internal standard and run in the ICP-MS using a dual-pass quartz spray chamber, PTFE nebulizer, syringe introduction system with a filtered enclosure (PrepFAST MX Auto-dilution System, Elemental Scientific), platinum cones and sapphire injector in a platinum-shielded quartz torch. The limits of determination (LoD) were calculated as three times the standard deviation of the blanks, multiplied by the total dilution factor used for each sample. Data quality for ICP-MS quantification was determined by using Certified Reference Materials 1643f (Trace elements in water, National Institute of Standards and Technology). Measured values for CRM 1643f were within 5% of the certified values. The ICP-MS instrument is in a filtered air positive pressure lab. Sample handling and dilutions were performed in laminar flow benches and using calibrated pipettors (Eppendorf Reference). All chemicals used were trace metal grade quality.

### *In vitro* GSR reconstitution assay

GSR activity was assayed as previously described^45^. Unless indicated otherwise, all solutions were prepared in 100mM Tris-HCl pH 7.5. In brief, 10μL of 100mM Tris-HCl pH 7.5 was added to each well of a white-walled, clear-bottom 96 well assay plate. If assaying inhibition by heavy metals, 20μL of ZnCl_2_, CuCl_2_, or FeCl_2_·4H_2_O at 10× the final concentration was added to each well; otherwise, 20μL of 100mM Tris-HCl pH 7.5 was added instead. If assaying inhibition by oxidizing agents, 20μL of diamide, sodium hypochlorite, or tBHP at 10× the final concentration was added to each well; otherwise, 20μL of 100mM Tris-HCl pH 7.5 was added instead. 50μL of human recombinant GSR (R&D Systems) resuspended at 1.2μg/mL was then added to each well, followed by 50μL of 4mM GSSG. Plates were loaded into a plate reader to measure absorbance for 50 cycles with 45s between readings, measuring at both 340nm and 380nm. After 5 cycles to set a baseline measurement, 50μL of 0.8mM NADPH was added to each well and plates were returned to the reader for the remaining 45 cycles. To compute GSR activity, the change in absorbance, ΔA_(340-380)_ was used with the Beer-Lambert law to calculate the millimolar concentration of NADPH consumed, ΔA/2.6936. This constant comes from the extinction coefficient of NADPH, 4.81mM^-1^ cm^-1^, and the path length of 200μL in a flat-bottom 96 well plate, 0.56cm.

### *E. coli* infection model

#### Inoculation

*Escherichia coli* (ATCC 12014) from a frozen glycerol stock was inoculated overnight at 32°C in 2×8mL of sterile nutrient broth (Research Products International). This recovered stock was then cultured overnight once more in 5mL of sterile nutrient broth. Bacteria were pooled in a 50mL conical, washed by addition of 35mL sterile PBS, and centrifuged at 4°C and 2000g for 5min. Pellets were then resuspended in sterile PBS for counting. The OD600 of the bacterial stock was used to compute bacterial density based on an empirical standard curve, following the formula CFU/mL = [OD600] × 4.51×10^9^. Bacteria were diluted to a 5e9 CFU/mL stock in sterile PBS. Each mouse was injected intraperitoneally into the lower right abdominal quadrant with 100μL of this stock, constituting a dose of 5×10^8^ CFU.

#### Bodyweight

Mice were weighed prior to inoculation, 6h post-infection, and every 12h thereafter for the first 5d of infection. Mice were weighed every 24h thereafter. Weighing was performed by placing mice in a plastic container on a tared scale. Weight was measured once mice were immobile and measurement was stable.

#### E. coli quantitation by dPCR

Peripheral blood was isolated from mice prior to inoculation as well as at 24h p.i. and 48h p.i. by retro-orbital bleed as described above. Immediately after isolation, 70μL of blood was combined with 30μL of sterile PBS and used as input for DNA isolation using the Monarch Spin gDNA Extraction Kit (New England Biolabs). DNA was eluted in 25μL, quantitated by a Qubit Fluorometer (Thermo Fisher Scientific), and stored at -80°C until all samples were collected. 20ng of DNA from each sample was loaded as input into digital PCR reactions on the Absolute Q Digital PCR System (Thermo Fisher Scientific) using TaqMan probe Ba04646242_s1 (Thermo Fisher Scientific). Samples were cycled 40 times between 95°C for 15s and 60°C for 60s.

#### CRP measurement

The remaining blood from retro-orbital bleeds harvested above was transferred to 1.5mL Eppendorf tubes and allowed to clot for 2h at room temperature. Coagulated blood was centrifuged at 4°C at 2000g for 15min. The serum supernatant was transferred to a fresh Eppendorf tube and stored at -80°C until all samples were collected. CRP was then measured using the Mouse C-Reactive Protein/CRP Quantikine ELISA Kit (R&D Systems), diluting each serum sample 1:5000.

#### Open field test

Prior to inoculation as well as at 24h p.i. and 48h p.i., mice were evaluated by open field test. In brief, individual mice were introduced to separate 16×16in acrylic chambers equipped with a SuperFlex sensor system (Omnitech Electronics). Mice were allowed to habituate for 15min prior to recording. Mice were recorded for 20min. Fusion v3.1 software was used to compute behavioral metrics from sensor measurements. Center time was defined as the time spent at least 1.5in away from all walls of the chamber. Open field tests were performed by the same experimenters at the same time each day, using the same chamber for each mouse each day, to ensure minimal external sources of variability.

#### Serum proteomics

Serum was collected as described above. 50μL of serum was used as input for low-abundance protein enrichment via magnetic beads per manufacturer instructions (PuriMag). Briefly, 1mg of nanoparticle magnetic beads was diluted with 50μL of wash buffer, then 50 μL of serum was added and incubated at 37°C for 1hr at 1000rpm. After incubation, beads were collected by magnetic separation and further washed with 300μL of wash buffer three times on magnet. The precipitate was resuspended with 40μL of lysis buffer A and heated at 95°C for 5min at 1000rpm with agitation. After cooling to room temperature, Lys-C and Trypsin solution buffer B was added, and the sample was incubated at 37°C for 2hr at 500rpm with shaking. The digestion process was stopped with stop buffer C. After centrifugation at 20,000g for 10min, supernatant was collected and cleaned by C18 peptide cleaning column. Peptides were eluted twice with 30μL of elution buffer and dried in a speed vacuum concentrator.

Proteins were reduced, alkylated, enzymatically digested, and desalted before drying at 60°C. Peptides were re-dissolved in solvent A (0.1% formic acid in water) and analyzed on a Vanquish Neo UHPLC system (Thermo Fisher Scientific) coupled to an Orbitrap Astral mass spectrometer (Thermo Fisher Scientific) with FAIMS. 1μg peptide sample was loaded onto an AUR3-15075C18-TS column (15cm×75μm ID, 1.7μm C18, Ionopticks Aurora Elite) and separated with a 14min gradient starting at 6% buffer B (80% ACN with 0.1% FA), followed by a stepwise increase to 45% in 11.5min with column flow rate of 400nL/min, 99% in 1min with column flow rate of 700nL/min, and remaining there for 1.5min with column flow rate of 1000nL/min. The column temperature was kept at 50°C. The mass spectrometer was run under data independent acquisition mode (DIA). For Orbitrap experiments, a survey scan was acquired at 380-980m/z, resolution 240000, normalized AGC target of 500%, maximum injection time of 3ms, and FAIMS CV was -42. For Astral experiments, the precursor mass range was 380-980m/z, normalized AGC target was 500%, and maximum injection time was 3ms. The HCD collision energy was 25%. The isolation window was 2m/z and the overlap between every window was 0 with loop time 0.6s and FAIMS CV -42.

DIA-NN^118^ (version 1.9.1) was used to analyze the DIA data with library-free method. The main parameters were enzyme: Trypsin/P; maximum missed cleavages: 2; fixed modification: carbamidomethyl (C); variable modifications: oxidation (M) and acetyl (protein N-term). The results were filtered by 1% FDR, and only those protein groups which passed this filter were used in downstream analysis.

### Analysis of human biobank data

CBC data from UKBioBank were imported into R alongside demographic metadata covering *APOE* genotype, age, sex and racial background (if available). Linear models relating *APOE* genotype to neutrophil frequency were constructed with other metadata values as covariates.

### Reanalysis of human melanoma single-cell data

*APOE* genotypes were called for each patient in the human melanoma single-cell data^66^ using VarTrix for both rs7412 and rs429358. The processed Seurat structure was then imported into R and subsetted to neutrophils (defined as clusters 10 and 13 on the basis of CSF3R, FPR1, FCGR3B, NAMPT, and MNDA expression). RNA counts were normalized and used as input for linear models and for pathway analysis via fGSEA.

### Human clinical cohort

#### Clinical study design and participant enrollment

Healthy adult volunteers were recruited through the Recruitment Core of the Rockefeller University Center for Clinical Translational Science under IRB-approved protocol NNE-1062. Participants were enrolled if they were generally healthy, between the ages of 18 and 99, and not currently pregnant. Exclusion criteria included current smoking, given the known effects of smoking on neutrophil function and NETosis. Additional exclusionary screening criteria were used and can be found in Supplemental Material 1. Briefly, participants were excluded if they were currently on medications that interact with the APOE pathway or directly affect neutrophil function or numbers, had any recent treatments or medical history that could confound results, or had any lifestyle factors such as heavy alcohol consumption. Of the 26 individuals screened, 3 were excluded due to active smoking (2 prior to enrollment, 1 following a post-enrollment protocol amendment), yielding 23 participants included in the analysis (Supplemental Material 2). The enrolled clinical cohort had a mean age of 49.0 ± 13.2 years (range 20–74), comprising 14 males and 9 females, and was racially and ethnically diverse, with 57% identifying as Black or African American.

#### Blood collection and complete blood count

At an initial screening visit, after informed consent and study enrollment, a 9mL blood draw was obtained by peripheral upper extremity venipuncture and used for *APOE* genotyping and complete blood count. Eligible participants returned within approximately 30 days for a second visit at which 18mL of blood was collected for experimental analyses. A subset of participants completed an optional third visit for repeat sampling where additional material was required. An aliquot of blood was used to measure complete blood counts for each patient as described above.

#### APOE genotyping

DNA was isolated from donor peripheral blood using the Monarch Spin gDNA Extraction Kit (New England Biolabs) according to manufacturer recommendations. Isolated gDNA was then used as input for PCR to amplify the *APOE* locus using the primer pair APOE-F3 GCCTACAAATCGGAACTGGA and APOE-R3 CTGCCCATCTCCTCCATC following the protocol 94°C for 10min, then 35 cycles of 98°C for 10s → 58°C for 30s → 72°C for 30s, then 72°C final extension for 2min before holding at 12°C. PCR products were purified using the NucleoSpin Gel and PCR Clean-up Kit (Macherey-Nagel) and sequenced by Sanger sequencing (Azenta), using the APOE-F3 primer. The resulting sequences were used to call genotypes for each patient.

#### qPCR, RNA-seq, and ICP-MS

Leukocytes were isolated from donor peripheral blood using RBC Lysis Buffer (BioLegend) according to manufacturer recommendations. 90% of the resulting leukocyte suspension was washed in base neutrophil media, resuspended in 1mL of cold PBS, and used as input for density gradient centrifugation as described above. Neutrophils were pipetted off, washed twice in cold PBS, and stored at -80°C in two aliquots until all samples were prepared.

One neutrophil aliquot from each donor was used for isolation of total RNA using the Zymo Direct-zol RNA kit per manufacturer’s instructions. The other neutrophil aliquot from each donor was subjected to ICP-MS as described above. Isolated RNA was used as input for both RNA-seq (Plasmidsaurus) as well as one-step qPCR reactions using the Luna Universal system (New England Biolabs). Primer sequences are in the table below. Samples were cycled as follows: 55°C 10min, then 95°C for 60s, then 40 cycles of 95°C 10s → 60°C 60s.

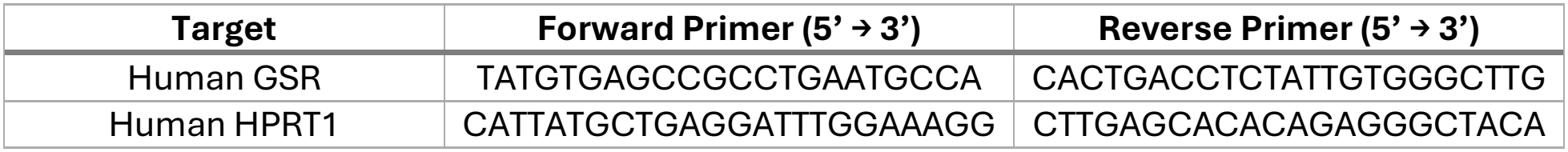

#### CellROX quantitation

The remaining 10% of the leukocyte suspension produced above was washed in base neutrophil media, then plated in a U-bottom 96-well plate at 37°C in base neutrophil media containing 5μM CellROX Deep Red with or without 1.6μM PMA for 20min. Cells were then washed once with Cell Staining Buffer and resuspended in Cell Staining Buffer containing 25 µg/µL DAPI. Cells were analyzed on an Attune NxT flow cytometer (Thermo Fisher Scientific). FSC and SSC gating was used to identify the neutrophil population.

### Generation of iNeutrophils

#### iPSC lines and maintenance

JiPSC001000, JiPSC001142, JiPSC001150, JiPSC001162 and JiPSC001268 were acquired from The Jackson Laboratory. Lines were maintained on Matrigel (Corning) in mTESR Plus (STEMCELL Technologies) supplemented with 50U/mL penicillin and 50μg/mL streptomycin (Life Technologies) at 37°C in 5% CO_2_. Cells were regularly tested to exclude *Mycoplasma* contamination.

#### Hematopoietic differentiation

Hematopoietic differentiation was performed as previously described^119^. In brief, differentiation was performed using the swirling EB method. Confluent iPSC colonies were dissociated using Accutase (Invitrogen) and resuspended in SPELS media supplemented with stage-specific growth factors. Mesoderm was induced using 4µM CHIR99021(STEMCELL Technologies), 30ng/mL Activin A (R&D Systems), 20ng/mL rhFGF2 (PeproTech) and 1µM Thiazovivin (Abcam). *HOXA* expression was facilitated with 3µM CHIR99021, 4µM SB431542 (STEMCELL Technologies), 25ng/mL rhVEGF (PeproTech), 20ng/mL rhFGF2 and 50nM RETA (Millipore Sigma). Hemogenic endothelium formation was facilitated with 20ng/mL rhBMP4 (R&D Systems), 10ng/mL SCF (R&D Systems), 2µM RETA, 150ng/mL rhVEGF, 20ng/mL rhFGF2, 10ng/mL rhIGF2 (R&D Systems) and 10ng/mL rhIGF1 (PeproTech). Endothelium-to-hematopoietic transitioning and further hematopoietic development were supported through the reduction of rhBMP4 and RETA (to 2ng/mL and 100nM respectively), removal of rhVEGF and supplementation of rhFGF2, rhIGF1(PeproTech) and rhIGF2 (R&D Systems) at 10ng/mL each plus 20nM SR1 (STEMCELL Technologies). On days 13 and 14, hematopoietic (CD34^+^) suspension cells were harvested and transferred to neutrophil inducing culture conditions.

#### Neutrophil differentiation

Neutrophil differentiation was performed as previously described^120^. In brief, CD34^+^ cells were resuspended at 0.1-0.2×10^6^ cells/mL in IMDM media (Life Technologies) supplemented with 10% human serum albumin (Millipore Sigma), 50U/mL penicillin, and 50 μg/mL streptomycin at 37°C in 5% CO_2_. Myeloid progenitors were expanded using 50ng/mL SCF (R&D systems), 50ng/mL Flt3L (PeproTech) and 10ng/mL IL-3 (PeproTech). From day 3 onwards neutrophil differentiation was induced through the addition of 10ng/mL GM-CSF (PeproTech) (day 3-7) and 10ng/mL G-CSF (Miltenyi Biotec) (day 7-10), followed by culture supplemented exclusively with 10ng/mL G-CSF from day 10-17. For neutrophil induction, cells were consistently kept at a density of 0.5×10^6^ cells/mL.

#### Validation of iNeutrophils

iNeutrophils were validated by both flow cytometry and Giemsa staining. For flow cytometry, cells were stained using the flow protocol described above with antibodies against CD10, CD11b, CD14, CD15, CD16, CD34, CD38, CD45, CD62L, and CD66b. Giemsa staining was performed as previously described^121^. Briefly, cells were adhered to gelatin-coated glass VWR micro slides (25×75×1mm) with a Thermo Shandon Cytospin 4 (10min, 800rpm). Slides were then placed in May-Grünwald stain (Millipore Sigma) for 3min then immediately transferred to Giemsa stain (Millipore Sigma) for 16min. The May-Grünwald-Giemsa-stained cells were rinsed with distilled water for 5min, allowed to dry and sealed with Cytoseal 60 (Epredia) and 22×40mm VWR no.1.5 micro glass cover slips prior to imaging.

### Statistical analysis

R version 4.3.3 and Python version ≥3.7 were used for data analysis. FlowJo software (Tree Star) was used for analysis of flow cytometry data. Blot quantification and densitometry were performed in Fiji^122^. No statistical methods were used to predetermine sample sizes; sample sizes were determined according to data reported in previous publications. Animals in the same litter were randomly assigned to different experimental groups and experimenters were blinded to these assignments.

## DATA AVAILABILITY

All sequencing data generated as part of this manuscript have been uploaded in both raw and processed form to GEO and will be made available upon publication of this work in a peer-reviewed venue.

## ACKNOWLEDGEMENTS

We thank the members of the Tavazoie lab for helpful discussions and insightful feedback during manuscript preparation. A.M. is supported by a T32 grant from the National Institutes of Health under award number GM132083. S.F.T. is supported by grants from the National Cancer Institute of the National Institutes of Health under award numbers R35CA274446, U54CA261701, R01CA257153, the Marlene Hess Center for Research on Women’s Health and Biomedicine, the Breast Cancer Research Foundation, a Chan Zuckerberg Investigator award, the Black Family Center for Human Metastasis, and Stavros Niarchos Foundation (SNF). This publication was supported in part by the National Center for Advancing Translational Sciences, National Institutes of Health, through Rockefeller University, Grant # UL1TR001866 (A.M.), UL1TR001866 (N.M.N.), and KL2TR001865 (N.M.N.). The authors thank members of the Rockefeller University Hospital, including Lucy Apiello for her role in recruiting the clinical study cohort, and Rhonda Kost and Genesis Burgos-Rivera from the Facilitation Team for their assistance from concept to conduct of the clinical study. The authors thank Manoj Kandpal and Hong Hur from the Rockefeller University Hospital Department of Research Bioinformatics for their contributions in *APOE* variant calling from the single-cell RNA-seq datasets. The authors thank Gregory M. Kent for assistance with Giemsa staining, Xiaobin Wang and the Memorial Sloan Kettering Laboratory of Clinical Pathology for assistance with hematology, and Diego Fernandez, Christopher Anderson, and the ICP-MS Metals Lab at the University of Utah for assistance with ICP-MS. Finally, the authors sincerely thank the patients who enrolled in the study.

## AUTHOR CONTRIBUTIONS

A.M. and S.F.T. conceived the study. A.M., E.S.A., and S.F.T. wrote the manuscript. A.M. and E.S.A. conducted experiments. N.M.N. coordinated the clinical cohort. B.J.W. prepared samples and analyzed data from TMT proteomics and cysteine profiling experiments with support from J.A.P. and S.P.G. V.A. generated iPSC-derived neutrophils with support from S.v.d.S. E.S.S. performed retro-orbital blood collection and assisted with mouse processing. S.F.T. supervised the study. All authors edited and approved the manuscript.

