## Supplemental 1: Clinical Study Criteria Checklist for "*APOE4* drives neutrophil immunometabolic dysfunction and bacterial infection susceptibility by impairing copper-glutathione homeostasis"

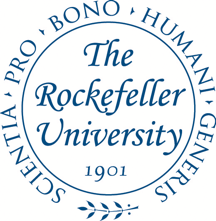
Eligibility Criteria Checklist

Rockefeller University

Protocol #: _______________

PI: ____________________

| **Inclusion** | **YES** | **NO** |
| --- | --- | --- |
| 1. Between the ages 18-99 | ☐ | ☐ |

(Must mark all YES for eligibility)

| **Exclusion** | **YES** | **NO** |
| --- | --- | --- |
| 1. Use of medications that interact with the APOE pathway:    a. Statins (e.g. atorvastatin, lovastatin, pravastatin)    b. PCSK9 inhibitors (e.g., evolocumab, alirocumab)    c. Fibrates (e.g. fenofibrate, gemfibrozil)    d. Niacin | ☐  ☐  ☐  ☐ | ☐  ☐  ☐  ☐ |
| 2. Use of medications that directly affect neutrophils:    a. G-CSF/GM-CSF or other colony stimulating factors (e.g. lenograstim, filgrastim)    b. Systemic corticosteroids (e.g. prenisone, methylprednisolone, dexamethasone)    c. Chemotherapy agents (if ever)    d. Immunosuppressive medications (e.g. tacrolimus, cyclosporine, azathioprine, methotrexate)    e. Biologics 1. Especially those targeting neutrophil pathways (e.g. reparixin, efalizumab) 2. TNF inhibitors (e.g. infliximab, etanercept, adalimumab) 3. IL1/IL6/IL17/IL23 inhibitors (e.g. anakinra, tocilizumab, secukinumab, guselkumab) 4. Complement inhibitors (e.g. avacopan, eculizumab) 5. Cell adhesion molecule inhibitors (e.g. natalizumab, vedolizumab, abciximab, eptifibatide, tirofiban). | ☐  ☐  ☐  ☐  ☐  ☐  ☐  ☐  ☐ | ☐  ☐  ☐  ☐  ☐  ☐  ☐  ☐  ☐ |
| 3. Medical conditions that impact neutrophil function:   1) Active infections 2) Autoimmune diseases 1) Primary immunodeficiencies 2) Hematologic disorders/malignancies 3) Bone marrow transplantation or other cellular-based therapies 4) Recent major surgery/trauma (within 6 weeks) | ☐  ☐  ☐  ☐  ☐  ☐ | ☐  ☐  ☐  ☐  ☐  ☐ |
| 4. Recent treatments that could confound results (prior to blood draw):   1) Recent vaccination (within 30 days) 2) Blood product transfusions (within 30 days) 3) Emergency room visits or hospitalizations (within 30 days) | ☐  ☐  ☐ | ☐  ☐  ☐ |
| 5. Lifestyle factors:   1) Heavy alcohol use (>5 drinks per day) 2) Smoking:    a) No current smoking (including cigarettes, marijuana, vaping, etc).    b) No use of nicotine products (gum, patches, etc), and/or have smoked in less than a year.    c) No current CBD or cannabis-related product use | ☐  ☐  ☐  ☐ | ☐  ☐  ☐  ☐ |
| 6. Pregnancy | ☐ | ☐ |

(Must mark all NO for eligibility)

Participant ID:__________ PI Signature: _________________________ Date: _______________
