## Supplemental 2: Clinical Study Demographics for "*APOE4* drives neutrophil immunometabolic dysfunction and bacterial infection susceptibility by impairing copper-glutathione homeostasis"

| Summary Statistics — Enrolled Participants (n = 23) | |
| --- | --- |
| **Participants screened** | 26 |
| **Excluded (smoking)** | 3 |
| **Enrolled for analysis** | 23 |
| **Age, mean ± SD (range)** | 49.0 ± 13.2 (20–74) |
| **Sex, Male / Female (percent)** | 14 (61%) / 9 (39%) |
| **Black or African American** | 13 (57%) |
| **White, non-Hispanic** | 5 (22%) |
| **White, Hispanic or Latino** | 2 (9%) |
| **Asian** | 1 (4%) |
| **Other, Hispanic or Latino** | 1 (4%) |
| **Black or African American, Hispanic or Latino** | 1 (4%) |
| **APOE Genotype** |  |
| **ε3/ε3** | 8 (35%) |
| **ε3/ε4** | 8 (35%) |
| **ε2/ε3** | 4 (17%) |
| **ε4/ε4** | 3 (13%) |
